# High-level visual surprise withdraws top-down inhibition within higher visual cortex and increases gain in V1

**DOI:** 10.64898/2026.12.10.772830

**Authors:** David Richter, Federica Bencivenga, Karl Friston, Marta I. Garrido, María Ruz

## Abstract

Perception is shaped by both sensory input and predictions derived from our prior knowledge. When our predictions mismatch the input, neural responses are often increased. This pattern of results has frequently been cited as a key piece of evidence for predictive processing, but only recently have studies shown what kind of surprise these putative prediction errors reflect. Specifically, prediction errors across the visual hierarchy, including in early visual cortex, scale predominantly with high-level visual surprise. As early visual cortex is unlikely to compute high-level surprise locally, how such signals arise in earlier visual areas is an open question. Here, we addressed this by re-analyzing fMRI data from a visual expectation paradigm and computing a trial-wise index of high-level visual surprise using a deep neural network. Using dynamic causal modelling (DCM), we arbitrated between candidate routes conveying high-level surprise across the visual hierarchy, including primary (V1), intermediate (LOC) and higher visual cortex (HVC). We found that high-level surprise reduced self-inhibition in V1, indicating a local gain increase, and progressively withdrew the net inhibitory feedback from HVC to LOC. Interestingly, we found no evidence that either cortico-cortical feedback connection to V1 was modulated by surprise. The effective connectivity signature of high-level surprise is therefore not a simple cascade of cortico-cortical feedback but involves at least two dissociable processes: a directed change in coupling between higher visual areas encoding high-level visual features, and an increase in V1 (modulatory) gain that is not explained by (driving) cortico-cortical feedback. These results inform accounts of prediction error signaling, suggesting that high-level surprise may modulate the earliest stage of visual cortical processing as a (Kalman) gain change, possibly reflecting an attentional or precision update.

## Introduction

Predictive processing theories frame perception as an inference process, with descending predictions and ascending precision-weighted prediction errors relayed between hierarchically organized cortical areas (Bastos et al., 2012; Clark, 2013; Friston, 2005; Rao & Ballard, 1999). Prediction errors are the mismatch between top-down predictions and bottom-up inputs. Consequently, larger neural responses to surprising compared to expected stimuli are a hallmark of predictive processing theories, and have been reported across species, modalities and paradigms (e.g., Kok, Jehee, et al., 2012; Meyer & Olson, 2011; Richter et al., 2018; for reviews see de Lange et al., 2018; Heilbron & Chait, 2018; Walsh et al., 2020; but also Feuerriegel et al., 2021; Solomon et al., 2021). However, across most studies surprise is treated as a binary quantity, that is, stimuli are either predicted or unpredicted. This binarization of surprise leaves an essential neurocomputational question unanswered: what kind of surprise does a visual prediction error represent?

Naturalistic stimuli contain a range of features, spanning many levels of description, from low-level (e.g., contrasts, edges) over high-level visual (e.g., object parts) to semantic features (e.g., meaning), and predictability varies across all those levels. For example, when hearing a car horn, we can strongly predict some features of what we will see, such as a rectilinear structure and rough object size, while other features, such as the color of the car, remain entirely unpredictable. Asking *what* the visual system predicts has recently become possible by decomposing surprise into its feature levels using deep neural network (DNN) representations (for a review see Richter, Uran, et al., 2025). Intuitively, we may expect a feature hierarchy of surprise across the visual stream, mirroring the well-established hierarchy of visual feature tuning (Groen et al., 2017; Hubel & Wiesel, 1962; Kanwisher et al., 1997; Kanwisher & Dilks, 2013; Kravitz et al., 2013; Kriegeskorte et al., 2008; Ringach et al., 2002) – i.e., primary visual cortex (V1) reflecting low-level surprise, while higher visual cortex (HVC), such as fusiform gyrus, shows high-level surprise; e.g., surprise about local edge orientations versus about the global form and appearance of an object, respectively. However, recent work using this feature-specific approach to prediction error computation suggests that high-level visual surprise may dominate even in V1. For instance, neural responses throughout the human ventral visual stream, including in V1, scale with high-level but not with low-level visual surprise, even in voxels whose visual response itself is best explained by low-level features (Richter et al., 2024). Similarly, firing rates in macaque V1 correlate with high-level, instead of low-level, image predictability (Uran et al., 2022), and mouse visual cortex shows a similar pattern of responses (Heilbron & De Lange, 2026). Thus, prediction error signals in early visual cortex appear to reflect features that these early areas do not represent. It is unlikely that V1 computes this high-level error locally, as it lacks the relevant tuning, and therefore a key question that remains unanswered is how this surprise signal is deployed across the visual cortical hierarchy.

Hierarchical predictive coding suggests that predictions may descend one level at a time and prediction errors are computed in terms of locally represented features (Friston, 2005; Rao & Ballard, 1999). Accounts based on feedback propagation of error signals allow errors generated at higher levels to be relayed via feedback across multiple earlier areas (Heeger, 2017; Whittington & Bogacz, 2019), where surprise may act as a scalar gain signal (Richter, Uran, et al., 2025). In hierarchical predictive coding schemes, this scalar signal is known as precision and corresponds to the predicted reliability of a prediction error (Bastos et al., 2012; Feldman & Friston, 2010; Friston & Kiebel, 2009; Garrido et al., 2009; Harrison et al., 2007; Kanai et al., 2015). When formulated in terms of Bayesian filtering this scaling is implemented as a Kalman gain (Rao, 1999); i.e., affording greater or lesser weight to ascending prediction errors, depending upon their predicted precision (cf. attentional gain).

Dynamic causal modelling (DCM; Friston et al., 2003) allows us to test these accounts by assessing the directed coupling between regions, distinguishing between feedforward, feedback, and self-connection effects. Critically, self-connections in DCM are thought to index the gain (Zeidman, Jafarian, Corbin, et al., 2019), or in terms of predictive coding, the precision of a region’s response (Brown & Friston, 2013; Feldman & Friston, 2010), whereas extrinsic connections (feedforward and feedback) index the influence one region exerts on another. These are the two mechanisms by which surprise should act to modulate neural responses according to predictive processing (Auksztulewicz & Friston, 2016; Garrido et al., 2008).

Here, we used DCM to chart how high-level visual surprise modulates effective connectivity across three hierarchical levels of the human ventral visual stream: V1 (early), object-selective lateral occipital complex (LOC; intermediate), and HVC (high-level). To this end, we re-analyzed fMRI data from participants who were exposed to object images whose identity was either expected or surprising, given preceding cues (Richter et al., 2024). We indexed trial-wise high-level visual surprise as the representational distance between the seen and the cue-predicted image in a late layer of a visual DNN; i.e., reflecting how different the two images were in terms of the high-level visual features this layer represents (Richter et al., 2024). Results show that high-level visual surprise increases the gain in V1 and progressively withdraws the observed net inhibitory feedback from HVC to LOC. Cortical feedback to V1, by contrast, was not modulated. High-level surprise therefore appears to be relayed by at least two dissociable mechanisms, one directed, plausibly content-bearing feedback signal between higher visual areas, and a gain change in V1, above and beyond the effects of cortico-cortical driving pathways.

## Results

### Paradigm, behavioral results, and analysis rationale

Human volunteers (*n* = 33) viewed colored object images, each preceded by a letter cue that probabilistically predicted the likely identity of the image. An example trial is depicted in Fig 1A. Expected images were seven times more likely to follow the associated cue compared to any other of the remaining seven (unexpected) images (Fig 1B). All images appeared equally often as expected and as unexpected images, with their expectation status only contingent on the preceding cue. Cue-image pairs and the set of the eight images differed across participants, selected from a set of 213 images, so that results were not dependent on specific cue-image combinations or limited to a small set of images. Participants were tasked to classify the image on each trial as animate or inanimate. Hence, the task did not require learning the statistical regularities, but participants benefited from predicting, responding faster (expected = 501 ms, unexpected = 517 ms; *t*_(32)_ = −5.86, *p* < 0.0001) and more accurately (expected = 96.8%, unexpected = 95.8%; *t*_(32)_ = 3.17, *p* = 0.003) to expected than unexpected images. For more details on the paradigm, stimulus selection, fMRI data acquisition and additional behavioral results see Richter et al. (2024).

**Fig 1.**
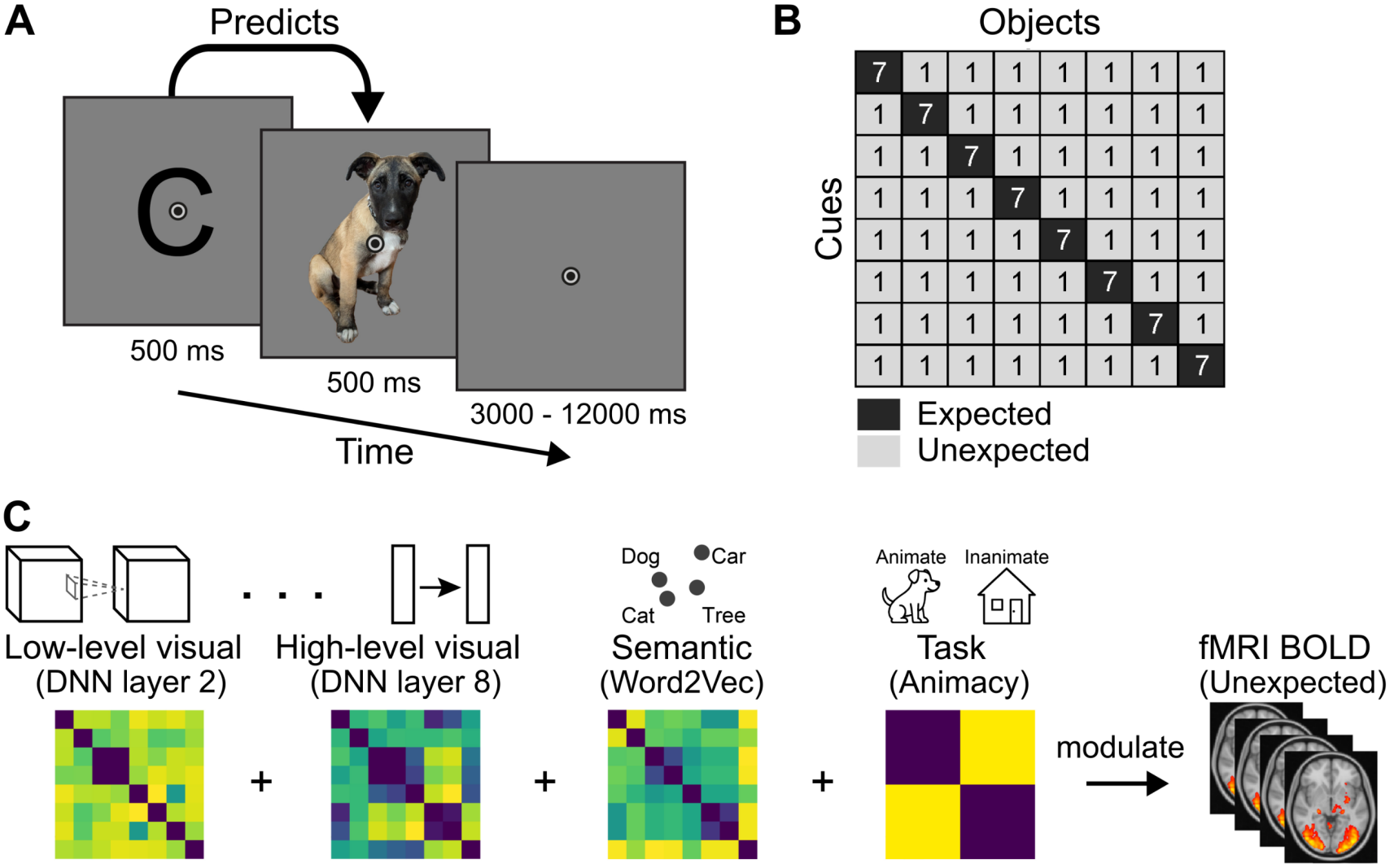
Paradigm and analysis rationale. **(A)** A single trial. A letter cue (500 ms) was followed by an object image (500 ms) and a variable intertrial interval (mean = 5,000 ms, range = 3,000-12,000 ms). Participants indicated by button press whether the image showed an animate or inanimate entity. **(B)** Transition probability matrix determining the cue-image associations. Each of eight letter cues was associated with one of eight images. The associated image was seven times more likely to appear than any other image given its cue. Cue-image pairings and image sets differed across participants. **(C)** Quantifying surprise and fMRI analysis rationale. On each unexpected trial, surprise was quantified as the representational distance between the unexpected seen image and the cue-predicted (expected) one in an early and a late layer of a DNN trained for naturalistic object classification. Therefore, across trials the same image could result in large high-level and small low-level surprise, or vice versa, depending on the representational distance between what was expected compared to what was actually seen. This was extended to semantic surprise, using a word-based metric (word2vec), and task-relevant animacy surprise. These four surprise metrics were then entered as parametric modulators in the fMRI GLM, plus one additional control model (untrained layer 8 DNN). This approach therefore allows for the identification of the feature level that the neural surprise signal reflects. In the DCM analysis the set of parametric modulators was reduced to only high-level visual (DNN layer 8) surprise, given the GLM results (Fig 2). Adapted from: Richter, Pena, et al. (2025).

### High-level visual surprise upregulates visual responses

Before turning to our primary question about connectivity, we first verified that the effect motivating the present analysis was evident with our analysis pipeline. To this end, we performed voxel-wise general linear model (GLM) analyses with expected and unexpected stimuli as regressors, and high-level visual surprise as parametric modulator. Trial-wise surprise was indexed as the representational distance between the image that was expected on each trial given the cue and the unexpected seen image (Fig 1C), in a late layer of AlexNet (Krizhevsky et al., 2012) trained on ecoset, a large scale ecologically motivated image dataset (Mehrer et al., 2021). Representations from late layers of this DNN have previously been shown to correlate with high-level visual cortex representations (Mehrer et al., 2021; Richter et al., 2024) and surprise, computed using this approach, has been shown to scale neural responses across visual cortex, including in V1 (Richter et al., 2024). Four additional surprise metrics were also included in this GLM. The representational distances between seen and expected images from an early layer of the same DNN (layer 2) served as a low-level visual surprise model. The distance between the category words describing the seen and expected images (word2vec) was used as a non-visual semantic model, and a binary animacy-category mismatch indexed animacy surprise. Finally, layer 8 distances from an untrained but otherwise identical network served as control. All of these five surprise metrics were entered as parametric modulators of the unexpected condition. Results showed that at the whole-brain level, high-level visual surprise (layer 8) was the only metric that upregulated visual responses (Fig 2A; two clusters at *p*_cluster FWE_ < 0.05, one in early to intermediate visual areas and one smaller cluster in intermediate to late visual areas; see S1 Table for more details). Thus, the more an unexpected image differed from the cue-predicted image, in terms of its high-level visual features, the larger the neural response across several levels of the visual hierarchy. No other surprise metric resulted in an increased BOLD response to visual input anywhere in visual cortex, including the untrained DNN. The modulation by high-level surprise (layer 8) therefore reflects a genuine representational effect, ruling out DNN architecture or image statistics alone as an explanation. Two other surprise metrics did show minor surprise modulations. Low-level visual surprise (layer 2) produced one spatially small upregulation of responses in left medial prefrontal cortex, and semantic surprise (word2vec) was associated with an attenuated BOLD response largely outside of visual cortex, encompassing the anterior and posterior cortical midline (anterior cingulate cortex, paracingulate and precuneus), and small clusters in left anterior insula, and right thalamus/hippocampus (S1 Table).

**Fig 2.**
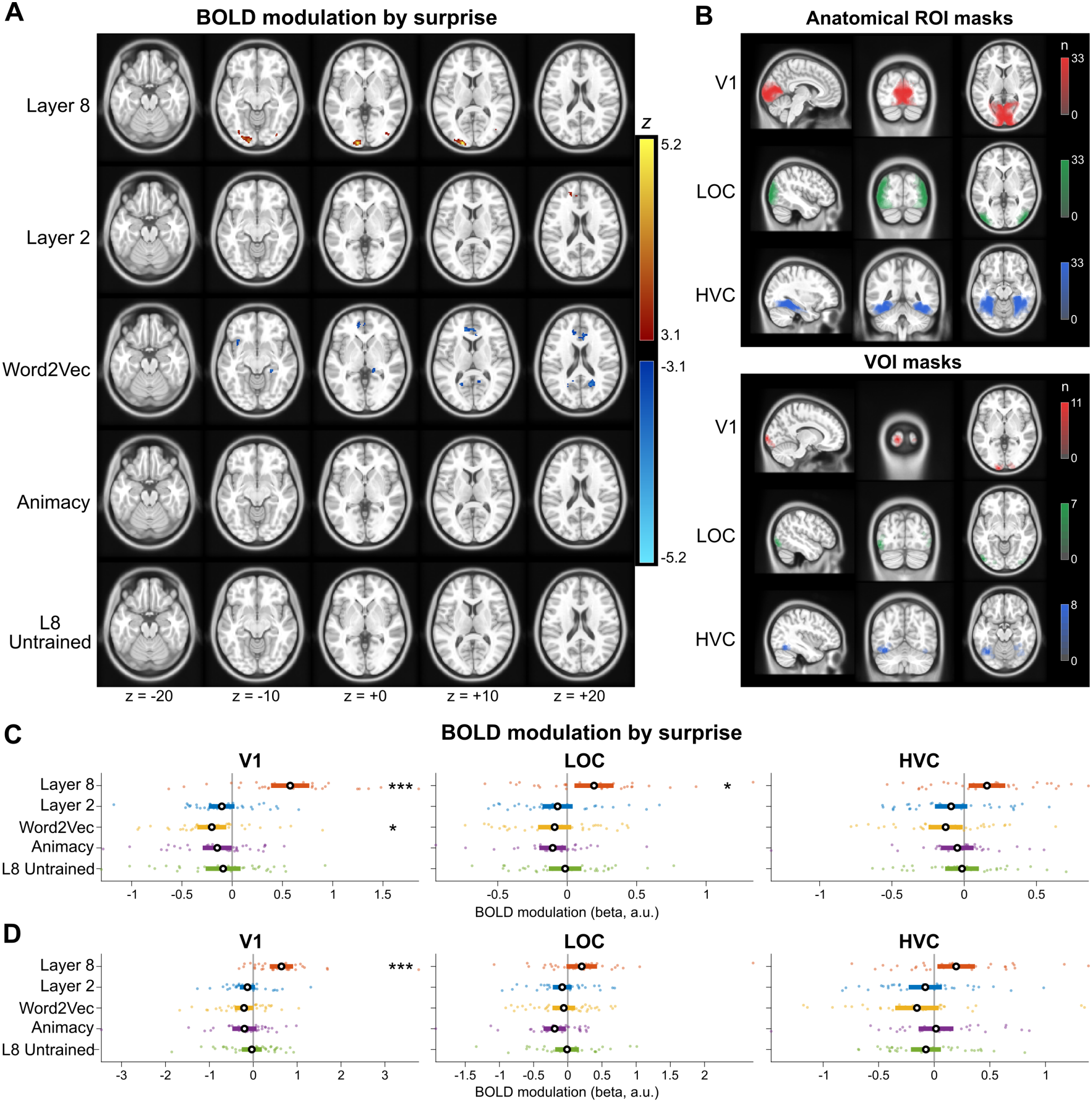
High-level visual surprise upregulates visual cortical responses. **(A)** Whole-brain analysis of the five surprise metrics depicted on the MNI152NLin2009cAsym template. Positive modulations of BOLD responses are shown in warm and negative modulations in cold colors (z statistics; FWE corrected *p* < 0.05). High-level visual surprise (layer 8) is the only metric upregulating neural responses within the visual system. **(B)** Coverage of the anatomical ROI masks (top) within which volume of interest (VOI) spheres could be placed and of the VOI spheres used for time-series extraction (bottom). Opacity scales with the number of participants whose mask included that voxel. For individual participants’ VOI placements see S1 Fig. **(C)** Region of interest analysis of the parameter estimates for the surprise metrics in V1, LOC and HVC, using anatomically and functionally defined masks from the original dataset (Richter et al., 2024) and **(D)** the VOI spheres from which the DCM analysis extracts the time series. VOI sphere centers were placed on peak stimulus driven voxels within the anatomical ROI masks (B, top panel). Points are individual participants. Marker and horizontal line show the mean and 95% confidence interval. One-sample t-tests against zero, FDR corrected across the five metrics within each region: * *q* < 0.05, ** *q* < 0.01, *** *q* < 0.001.

Next, we tested whether this pattern of results held within the regions modeled in the DCM analysis (V1, LOC, HVC), using two mask types (Fig 2B). First, using the anatomically defined and functionally constrained masks from the original dataset (Richter et al., 2024), we showed that high-level visual surprise significantly upregulates BOLD responses across regions of interest (ROIs; Fig 2C), with the strongest modulation in V1 (*t*_(32)_ = 6.17, *p*_FDR_ < 0.001), then LOC (*t*_(32)_ = 2.79, *p*_FDR_ = 0.044) and the weakest modulation in HVC, where it did not survive correction for multiple comparisons (*t*_(32)_ = 2.53, *p*_FDR_ = 0.083, *p*_uncorrected_ = 0.017). None of the other four surprise metrics upregulated the responses in any ROI, and only semantic surprise (word2vec) reached statistical significance in V1, but as a small negative modulation (*t*_(32)_ = −2.86, *p*_FDR_ = 0.019). Second, we also assessed surprise induced modulations within the smaller volumes of interest (VOIs) from which DCM extracts its time series (Fig 2B; for per-participant VOI sphere placement and coordinates see S1 Fig and S2 Table). In brief, for each participant, VOIs were 6 mm spheres centered on the peak stimulus response (all-conditions F-contrast) within each region’s anatomical mask, with all three VOIs placed in the hemisphere with the larger overall stimulus response (for details see Materials and Methods; S1 Fig; S2 Table). The pattern of results (Fig 2D) was qualitatively identical but less pronounced (V1: *t*_(32)_ = 4.91, *p*_FDR_ < 0.001, HVC: *t*_(32)_ = 2.38, *p*_FDR_ = 0.118, *p*_uncorrected_ = 0.024), particularly in LOC (*t*_(32)_ = 1.86, *p*_FDR_ = 0.181, *p*_uncorrected_ = 0.072). This was expected, because the VOI spheres were smaller and centered on the stimulus response, which may not cover the most surprise-sensitive voxels. For this reason, we later performed an additional control DCM analysis using the most surprise-sensitive voxels. In sum, the whole-brain and ROI results replicate the effect reported in the original study (Richter et al., 2024) using an independent analysis pipeline, and more importantly, justify focusing on high-level visual surprise in the connectivity analysis.

### DCM analysis

To assess how high-level visual surprise may change how visual areas communicate, and specifically how high-level surprise may manifest in V1, we specified a three-region bilinear DCM comprising a simplified version of the ventral visual hierarchy (Fig 3A). V1 served as an early visual area, LOC as intermediate and HVC as a high-level visual area. All six extrinsic connections between these areas and all three self-connections were modeled as free parameters. Expected and unexpected image onsets were used as driving inputs to V1, following the functional anatomy of the ventral visual stream and in line with prior work (Kok, Rahnev, et al., 2012). To assess how surprise modulates the coupling or gain within the network, surprise was modeled as a parametric modulator of the unexpected condition and was allowed to modulate every connection in the DCM model, including the self-connections, but was not a driving input itself. This choice was motivated by the fact that a driving input represents an exogenous drive (i.e. a property of the stimulus that impinges on the system), whereas surprise is a context-sensitive quantity that the brain must compute by comparing a prediction against the input. The surprise modulator was mean-centered (orthogonalized with respect to the unexpected main effect), thus its parameters index connectivity changes of residual surprise on top of the average unexpected response, separating them from the generic differences in the response to unexpected compared to expected stimuli. In other words, here we assessed how the *magnitude* of high-level visual surprise reshapes effective connectivity in the visual cortical hierarchy. Evidence is reported as posterior probabilities and Bayes factors (BF) with the descriptive bands of Kass and Raftery (1995).

**Fig 3.**
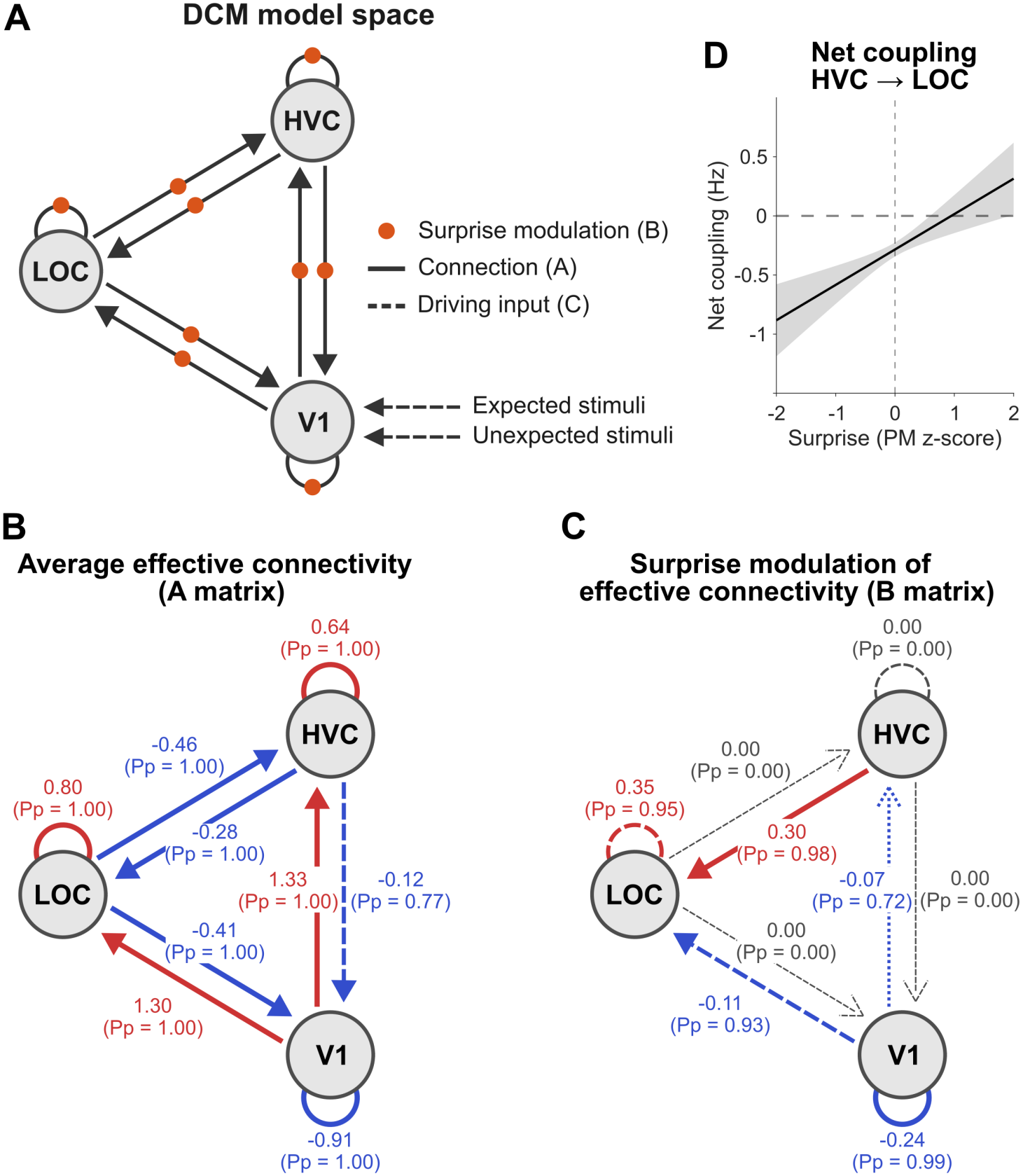
High-level visual surprise increases V1 gain and withdraws inhibitory feedback to LOC, without modulating cortical feedback into V1. **(A)** Structure of the full DCM. Three visual regions (V1, LOC, HVC), with all six extrinsic connections and all three self-connections free in the average connectivity (A) matrix. Expected and unexpected image onsets are driving inputs (C) to V1. High-level visual surprise is free to modulate every connection (B). **(B)** Average effective connectivity (A matrix), Bayesian model average. Values are estimated parameter (Ep) with the posterior probability (Pp) that the parameter is non-zero; extrinsic connections in Hz, self-connections as log-scaling parameters. Solid lines Pp > 0.95. Dashed lines Pp > 0.75. Dotted lines non-zero connections with Pp < 0.75. Gray connections pruned to zero. Red denotes positive Eps, blue negative Eps. **(C)** Modulation of effective connectivity by high-level visual surprise (B matrix), Bayesian model average, same format as (B). High-level visual surprise reduces self-inhibition in V1 (i.e. local gain increase) and increases HVC→LOC coupling, while both cortical feedback connections into V1 are pruned to zero. Note: Eps on the diagonal (self-connections) and off the diagonal (extrinsic connections) are *not* on the same scale. **(D)** Net coupling as a function of surprise for HVC→LOC, shown as A + *u*·B in Hz, in standard deviation units of the parametric modulator. Error shading denotes 90% credible bands.

### Average effective connectivity (A matrix) recapitulates the visual hierarchy

DCM modulatory parameters must be interpretable against the baseline coupling they modulate. Therefore, we first estimated the average effective connectivity of the network (A matrix). The average connectivity matrix revealed the expected pattern of forward and feedback connections along the visual hierarchy (Fig 3B; S3 Table). Feedforward connections from V1 were strongly excitatory (V1→LOC estimated parameter, Ep = 1.30 Hz and V1→HVC Ep = 1.33 Hz; posterior probability, Pp = 1.00 and Bayes factor, BF > 10,000 for both). Hierarchical descending connections were net inhibitory; i.e., activity in the higher area reduced activity in the lower area (LOC→V1 Ep = −0.41 Hz and HVC→LOC Ep = −0.28 Hz, both Pp = 1.00, BF > 10,000), consistent with a suppressive influence of predictive feedback. Feedback from HVC directly to V1 was weak and less well supported (Ep = −0.12 Hz, Pp = 0.77, BF ≈ 3). Self-connections, which are by design inhibitory in DCM, differed in strength across ROIs, but all were well supported (all Pp = 1.00, BF > 10,000). Relative to the default prior of −0.5 Hz, V1 was less self-inhibited (Ep = −0.91; −0.20 Hz) compared to LOC (Ep = 0.80; −1.12 Hz) and HVC (Ep = 0.64; −0.95 Hz).

HVC receives V1-driven signals by two parallel routes, an indirect hierarchical cascade through LOC and a direct skip connection (V1→HVC). The two parameters (LOC→HVC and V1→HVC) were uncorrelated at the group level (posterior correlation *r* = −0.05; S2 Fig), but negatively correlated within participants (mean r = −0.49), indicating a partial trade-off. Notably, the nature of these two paths is qualitatively different. While V1 exerts an excitatory feedforward drive on HVC, the connection from LOC to HVC departs from the expected visual cascade evident above, being negative (Ep = −0.46 Hz, Pp = 1.00, BF > 10,000). This may reflect a net inhibitory regulatory refinement of LOC that shapes HVC activity, on top of the direct excitatory coupling from V1 that drives HVC activation.

### High-level visual surprise reduces self-inhibition in V1

Our primary question was which connections change as a function of high-level visual surprise. To answer this question, we used Bayesian model reduction (BMR) with an automatic (greedy) search over combinations of the nine free modulatory parameters in our DCM model, followed by Bayesian model averaging. Results are depicted in Fig 3C and tabulated in S4 Table.

The best-supported modulation by high-level surprise was on the self-connection of V1 (Ep = −0.24, 90% credible interval, CI = [-0.36, −0.12], Pp = 0.99, BF ≈ 100). Because self-connections are by design inhibitory in DCM, a negative modulatory parameter means that surprise *reduced* self-inhibition; i.e., resulting in a net increase in V1 gain. Expressed as net coupling (see Materials and Methods), V1 self-inhibition decreased from −0.20 Hz at the average unexpected event (i.e., average V1 self-connection; Fig 3B) to −0.16 Hz at 1 SD of surprise (S5 Table). Thus, surprise reduced V1 self-inhibition by ~21% per SD. Under surprise, V1 was therefore less self-inhibited and correspondingly more responsive to input. This modulation was separable from all other modulations at the group level (|*r*| ≤ 0.12) and from baseline V1 self-coupling within participants (mean *r* = 0.04; S2 Fig). The gain change in V1 observed here likely constitutes the mechanistic counterpart of the modulation of V1 amplitudes by high-level surprise that was evident in the GLM analysis (Fig 2).

### Surprise reverses inhibitory feedback from HVC to LOC

The second well-supported high-level surprise modulation of effective connectivity was on the feedback connection from HVC to LOC (Ep = 0.30 Hz, 90% CI = [0.15, 0.45], Pp = 0.98, BF ≈ 41). Because baseline HVC→LOC coupling was net inhibitory (−0.28 Hz; Fig 3B), that is, at average surprise, activity in HVC reduced activity in LOC, a positive modulation means that surprise progressively withdraws inhibition. In terms of net coupling, i.e., the total strength of the connection at a given level of surprise (average connectivity plus surprise-dependent change: A + *u*·B, where *u* is surprise in SD; see Materials and Methods), the feedback connection changed from −0.28 Hz for average unexpected stimuli to 0.02 Hz at 1 SD of surprise (90% CI = [-0.15, 0.18]; point estimate crosses zero at 0.95 SD), and to 0.31 Hz at 2 SD (90% CI = [0.01, 0.62]; marginal posterior probability that net coupling was positive = 0.96). Suppressive feedback from HVC to LOC was thus abolished at moderate levels of surprise and even reversed at high levels (Fig 3D; S5 Table), implying that under strong surprise HVC drives LOC responses rather than suppressing them.

This modulation co-occurred with an increased self-inhibition in LOC, although supported by only positive (instead of strong) evidence (Ep = 0.35, 90% CI = [0.13, 0.57], Pp = 0.946, BF ≈ 18; from −1.12 Hz to −1.59 Hz at 1 SD of surprise; S5 Table). The two modulations were not completely independently identifiable (posterior correlation *r* = 0.57 at the group level, mean *r* = 0.72 at the subject level; S2 Fig). Therefore, these modulations should be interpreted as one coupled change in the drive to LOC under surprise.

Finally, an attenuation of the feedforward drive from V1 to LOC was evident, also supported by positive evidence (Ep = −0.11 Hz, 90% CI = [-0.18, −0.03], Pp = 0.93, BF ≈ 12). Against the strong average connectivity of 1.30 Hz this reduction was modest. Moreover, in contrast to the modulation of feedback from HVC to LOC, the feedforward drive from V1 to LOC did not flip sign and remained positive at every tested level of surprise (1.19 Hz at 1 SD; 1.08 Hz at 2 SD; S5 Table) but was progressively attenuated as surprise increased.

### Surprise does not modulate cortical feedback to V1

It is also informative to consider the parameters that were precluded by the BMR. Four of the nine modulatory parameters were pruned by the automatic search (Pp = 0.00; Fig 3C); i.e. providing evidence for the absence of a modulation by surprise. Critically, this included both cortico-cortical feedback connections into V1: LOC→V1 and HVC→V1, which were both pruned to zero in the automatic search. To further quantify the evidence against modulated feedback into V1, we compared 21 pre-specified model architectures (S3 Fig; S6 Table). In brief, the model family in which surprise modulated V1 only through its self-connection was favored (Pp = 0.82) over the family in which feedback into V1 was modulated (Pp = 0.17; BF ≈ 4.8, i.e. positive evidence against modulated feedback), and the family in which neither was modulated was ruled out (Pp = 0.01). Moreover, looking at individual model contrasts, replacing the modulation of the V1 self-connection with modulated feedback from LOC made the model far worse (BF ≈ 1216), and adding both feedback modulations (LOC→V1 and HVC→V1) to the best-supported model substantially reduced its evidence (BF ≈ 84), as did only adding feedback from LOC to V1 (BF ≈ 12). In sum, the response of V1 to high-level visual surprise was well supported, was attributed to the gain of V1 itself, and was not carried by surprise-dependent change in cortico-cortical feedback into V1 from LOC or HVC.

### The connectivity pattern is robust to analytical choices

To ensure that the above reported results were robust, we performed four control DCM analyses, each modifying one aspect of the primary analysis (for details see: Materials and Methods, and for all results: S4 Fig). First, because VOIs were centered on the all-conditions F-peak (essentially indexing stimulus responsiveness), they may have missed the most surprise-sensitive voxels (Fig 2B-D). We therefore repeated the DCM analysis but centered each VOI on the participant’s peak surprise modulation in the anatomical ROIs. The primary analysis avoided this definition, because selecting voxels by the surprise effect may bias the modulatory estimates, but it nonetheless provided an important control to ensure that significant modulations of effective connectivity by high-level surprise were not missed due to the VOI selection procedure. Second, DCM estimates regional hemodynamic parameters alongside the connectivity parameters, and the estimated hemodynamic transit times in LOC and HVC were on average shorter than SPM’s prior expectation (LOC: mean 1.25 s; HVC: mean 1.30 s; prior expectation 2 s; S7 Table). To test whether connectivity results were sensitive to the hemodynamic priors, we halved the prior variance of the hemodynamic parameters, which shrinks their estimates towards the prior expectations. Third, we placed all VOIs in the left hemisphere instead of selecting the most stimulus responsive hemisphere per participant, thereby further testing whether results depended on the exact VOI selection procedure. Finally, we excluded one participant with a hemodynamic estimate more than 3 SD from the group mean (S7 Table; Materials and Methods) as an outlier.

In all control analyses, the three key results remained unchanged. High-level visual surprise reliably reduced V1 self-inhibition (all Pp ≥ 0.98) and increased HVC→LOC coupling across all control analyses, although compared to the main analysis, evidence for the latter modulation was reduced from strong to positive evidence in the tightened hemodynamic priors (Pp = 0.93, BF ≈ 13) and left-hemisphere VOIs (Pp = 0.91, BF ≈ 10) control analyses, but remained strong in the dropped outlier and VOIs centered on surprise peak voxels control analyses (both Pp ≥ 0.98). Finally, feedback connections to V1 from both LOC and HVC were pruned in all analyses (Pp = 0.00), except for weak evidence for a negative HVC→V1 modulation within the surprise-defined VOI mask control (Pp = 0.70, BF ≈ 2.3). For more details see S4 Fig. In sum, multiple control analyses supported the reliability and robustness of the results.

### Participant-level diagnostics

No participants were excluded based on DCM fit quality, because the parametric empirical Bayes (PEB) framework down-weights participants with noisy data and uncertain parameter estimates (Zeidman, Jafarian, Seghier, et al., 2019). We nonetheless examined participant-level diagnostics to ensure the reliability of results, including explained variance, which was on average 16.1% (SD = 6.4%, range = [7.0%, 34.4%]; S7 Table), comparable to Zeidman et al. (17.3%; Zeidman, Jafarian, Corbin, et al., 2019). For additional diagnostics see: S1 Text, S5 Fig, S6 Fig, and S2 Table.

## Discussion

Recent studies using feature-specific analyses of sensory prediction errors suggest that neural responses even in the earliest visual cortical areas (e.g., V1) scale with high-level rather than low-level visual surprise (Heilbron & De Lange, 2026; Richter et al., 2024; Richter, Pena, et al., 2025; Richter, Uran, et al., 2025; Uran et al., 2022). This pattern of results is surprising, given that these early visual areas are not tuned to represent high-level visual features, and therefore unable to compute a high-level surprise signal. Here, we asked how high-level surprise modulates connectivity throughout the visual cortical hierarchy and whether such surprise signals may reach early visual areas via cortico-cortical feedback from later visual areas that encode high-level visual features. Results from the DCM analysis showed that high-level visual surprise reshapes feedback within the visual cortical hierarchy, reducing and ultimately, under very high surprise, reversing the net inhibitory feedback that HVC exerts over LOC. However, surprise did not modulate cortico-cortical feedback to V1, either from intermediate area LOC or from high-level visual cortex (HVC). Instead, the surprise response in V1 was modulated through local gain mechanisms, with surprise significantly reducing the self-inhibition in V1 and thereby increasing its responsiveness to surprising input. Our effective connectivity results therefore suggest that high-level visual surprise may be relayed via two mechanisms, (1) directed feedback from high-to-intermediate visual areas (HVC→LOC), and (2) a regional modulation of gain in V1, possibly delivered by a different pathway than the modeled cortico-cortical driving feedback.

### Gain changes in V1 driven by high-level surprise without modulated cortico-cortical feedback

In DCM, self-connections set the rate at which regions inhibit themselves and thereby control the gain of their responses to input. A negative modulation, as observed here for V1, reduces self-inhibition and hence raises gain. High-level visual surprise induced gain changes in V1 are expected, given prior work (Richter et al., 2024), but this modulation was not associated with any driving cortical feedback connection to V1. This latter observation is unexpected, as V1 does not possess the kinds of neural representation to compute a high-level visual prediction error locally, hence implying sources beyond V1 in these computations. Here, we consider two possible accounts of these results. First, the gain change may be relayed by a route outside the modeled network. Two routes are plausible, which may act simultaneously, while differing in nature and function. The pulvinar has been proposed as a controller of cortical precision (Kanai et al., 2015) and has been implicated in the routing of prediction-related signals (Saalmann et al., 2012; Saalmann & Kastner, 2009; Tao et al., 2026). Moreover, in the mouse, pulvinar input to V1 selectively amplifies responses to unexpected stimuli, gated by local vasoactive intestinal polypeptide (VIP) interneurons (Furutachi et al., 2024; Furutachi & Hofer, 2026), suggesting a relatively fast and potentially stimulus-selective route of surprise signaling via pulvinar. Additionally, diffuse neuromodulatory projections constitute a second, probably slower and more global route of surprise signaling. The locus coeruleus noradrenergic system responds to surprising salient events (Yu & Dayan, 2005) and projects broadly across sensory cortex, resulting in non-selective gain increases (Aston-Jones & Cohen, 2005). This route is further supported by previous work suggesting that pupil dilation, a coarse proxy for noradrenergic and cholinergic engagement, correlates with the magnitude of the prediction errors in V1 (Richter & de Lange, 2019). Another plausible candidate for neuromodulatory mediation of gain control is the cholinergic system (e.g., Lawrence, 2008; Moran et al., 2013; Pinotsis et al., 2017; Vossel et al., 2014). Unfortunately, we could not test these hypotheses directly, as no surprise metric modulated pulvinar responses in the present analysis and pulvinar signal quality was insufficient for a reliable analysis (S7 Fig; see Limitations).

The second plausible account is that surprise signals may reach V1 via cortico-cortical feedback but without a change in effective connectivity. For example, the withdrawal of HVC→LOC inhibition under surprise might propagate onward to V1 through the unmodulated LOC→V1 connection. However, such propagation is part of our model, and models without additional modulation of V1, in which V1 only inherits surprise effects via cortico-cortical feedback from LOC and HVC, were less supported (S6 Table). Therefore, unmodulated feedback alone does not appear to suffice to account for the surprise induced effects in V1. That said, cortical feedback may nonetheless contribute to this if it acts on V1 gain directly (see below). Future work using more direct measurements of feedback drive is needed to arbitrate between these mechanisms.

### Withdrawal of inhibitory feedback within the higher visual hierarchy

Baseline feedback from HVC to LOC was net inhibitory, in line with previous work suggesting that predictive feedback suppresses responses in lower areas (de Lange et al., 2018; Egner et al., 2010; Kok, Jehee, et al., 2012; Richter et al., 2018). High-level surprise withdrew this inhibition in a graded fashion until it was abolished at moderate levels of surprise, and at large amounts of surprise even reversed it to a net excitation (Fig 3D; S5 Table). This result is in line with the notion that descending feedback may carry current predictions and that these predictions become less applicable as seen objects diverge significantly from the expected ones in terms of their high-level visual features. That is, when the prediction largely matches current input, feedback explains away and suppresses activity in earlier areas, but the more it mismatches, the more suppression is released and ultimately even replaced by an active driving influence, potentially reflecting a revised prediction or a high-level (modulatory) signal being relayed downward (Heeger, 2017; Whittington & Bogacz, 2019).

We note that this modulation could not be well separated from the accompanying increase in self-inhibition at LOC, supporting a coupled change in the drive to LOC under high-level visual surprise. Interpreting this combination suggests that intermediate visual areas become less intrinsically excitable while receiving stronger top-down influence, which may reflect an increased dominance of descending compared to ascending signals. Together with the attenuation of the feedforward drive from V1 to LOC, the overall pattern may thus reflect a shift at intermediate levels away from bottom-up input towards top-down correction when high-level predictions fail. Specifically, high-level visual prediction error signals and corresponding model updates may increasingly arrive at LOC via feedback from HVC under high-level surprise. At the same time early sensory sensitivity to input increases in V1 (increased gain), and this non-specific amplification in V1 is prevented from interfering with the selective updating at LOC via the reduced feedforward drive.

### Which implementation of predictive processing?

Hierarchical predictive coding posits that each area computes errors relative to predictions it receives from the level above, such that errors in higher areas represent high-level features and those in lower areas low-level features (Friston, 2005; Rao & Ballard, 1999). The withdrawal of inhibitory HVC→LOC feedback under high-level surprise, observed here, is in line with this account, and may reflect a revised top-down prediction following a high-level error. That V1 responses scale with high-level surprise, on the other hand, is more difficult to reconcile with this simple “explaining away” account (Heilbron & De Lange, 2026; Richter et al., 2024; Richter, Uran, et al., 2025; Uran et al., 2022), and our results pose a further challenge. Specifically, modulations in V1 were not accompanied by modulated feedback to V1 from the areas that represent high-level features (HVC), but were only evident as a change in local gain. On this simple “explaining away” account (Murray et al., 2002), we would not expect errors about high-level features to be expressed as a gain change in an area that does not represent these features.

However, local gain modulation is precisely where predictive coding implementations set a second quantity worth discussing, the precision of prediction errors. In these formulations a prediction error is weighted by its precision (estimated reliability), which has been proposed to be encoded by the gain of the neural population (Rao, 1999). Modulations of self-connections, as observed here in V1, are therefore the canonical DCM signature of precision weighting (Brown & Friston, 2013; Feldman & Friston, 2010; Zeidman, Jafarian, Corbin, et al., 2019). However, at first glance, precision weighting would predict that V1 responses should scale with both high- and low-level surprise. That is, if V1 responses reflect precision-weighted prediction errors, ξ = Π·ε, with the error ε expressed in V1’s representations and the precision Π set by high-level inference, both terms should modulate V1 responses. Yet, V1 responses scaled exclusively with high-level but not low-level visual surprise. This apparent paradox can be resolved by elaborating on what ε encodes. In vanilla predictive coding, the prediction error is the discrepancy between what is currently predicted and what is currently sensed and not between what was anticipated and what occurs (Friston, 2005). Therefore, if cued anticipation does not affect V1’s moment-to-moment prediction, the ongoing prediction in V1 is roughly “no stimulus” until a stimulus arrives. Any stimulus, expected or unexpected, then evokes a prediction error of a similar amplitude, and consequently the expectation effect measured here would be expressed only by the precision – i.e., predictions about predictability (Feldman & Friston, 2010; Kanai et al., 2015). Thus, on this account, low-level surprise indexes a quantity that is not encoded by V1’s ε, whereas high-level surprise tracks trial-wise variation in precision (Π), which is evident here through its modulation of stimulus-evoked responses; a change in V1 gain.

But why would precision scale with high-level surprise? Precision must be inferred, and because it depends on causes represented at higher levels, the expected precision of an area’s prediction errors is predicted by higher hierarchical levels; i.e., a second-order prediction (Feldman & Friston, 2010; Kanai et al., 2015). When an expectation is violated, prediction errors lead to a revision of predictions about precision and content (Brown & Friston, 2013; Feldman & Friston, 2010), with the latter plausibly evident in the withdrawal of HVC→LOC inhibition under surprise seen here. Importantly, cue-induced expectations are priors held across longer temporal contexts, and such slower contexts are proposed to be encoded at higher levels than the fast moment-to-moment sensory dynamics unfolding at lower levels (Kiebel et al., 2008). Consequently, on this account, cue-induced prediction errors ought to arise at higher levels and be represented in terms of features that these higher areas represent, as seen in the present data. Crucially, the larger this high-level error, the less reliable the cue-based prior may have become, and the more the perceptual set must be revised; i.e., a decrease in *prior* precision and an increase in *sensory* precision (Parr & Friston, 2017). That said, while the cue-induced prediction must be held across a longer temporal context (from cue to stimulus onset), the prediction error itself is rapidly computed, with high-level surprise modulating EEG responses within ~190 ms following stimulus onset (Richter, Pena, et al., 2025), suggesting that the revision of precision occurs during the evoked response itself (Brown & Friston, 2013). The revision of precision would thus allow V1 gain to be modulated by high-level surprise without V1 itself representing high-level features, because its precision is predicted by higher levels, whose priors are revised relative to the magnitude of the high-level prediction error. Notably, because prior precision would be encoded at higher levels and sensory precision at lower levels, this revision naturally accommodates opposite gain changes across the hierarchy; i.e., a decreased gain at higher levels (here seen in LOC) and increased gain in lower levels (here V1). The precision signal could reach V1 via any pathway that influences V1 gain, including top-down gain control by higher visual areas (Brown & Friston, 2013), pulvinar-mediated precision control (Kanai et al., 2015) or neuromodulatory gain based on high-level inference (Feldman & Friston, 2010).

Alternatively, prediction errors may be computed at higher levels of abstraction and the resulting magnitude of surprise is broadcast to earlier areas as a scalar signal that increases local gain (Richter, Uran, et al., 2025). This account does not require a full hierarchical predictive coding scheme with level-specific predictions of precision, and is thus arguably more parsimonious, albeit less flexible and, at present, a less well-developed account. It does, however, readily explain the V1 gain change and the absence of low-level surprise modulations in V1, because V1 would only receive a scalar signal reflecting the magnitude of surprise computed in higher areas. The present results refine this account, by suggesting that this surprise signal may not modulate cortico-cortical feedback from LOC or HVC to V1, but may reach V1 as a gain signal, whether via top-down gain control or a route outside the modeled network, e.g., pulvinar (Furutachi et al., 2024; Furutachi & Hofer, 2026). However, our results also challenge this account, as a uniform broadcast signal does not readily explain the opposite sign of the gain changes in V1 and LOC.

Finally, DCM estimates the strength of coupling between regions but not the representational content carried by these connections. Our analysis thus cannot assess whether a content-specific prediction reaches V1 via unmodulated feedback. Therefore, it is also possible that V1 may evaluate higher-order mismatches locally, as proposed by comparator accounts (Roelfsema & De Lange, 2016; also see: Richter, Uran, et al., 2025). In sum, our results constrain the routes by which high-level surprise may reach V1 but cannot conclusively arbitrate between the above outlined accounts. Although the opposite gain changes in V1 and LOC more naturally fit with level-specific precision, both precision weighting and a scalar surprise signal predict that V1 gain should scale with high-level surprise. Ultimately, the accounts differ in what this signal represents (precision, the magnitude of surprise, or a locally computed error) and therefore could be dissociated in future work, for example by manipulating the reliability of predictions or analyzing the representational content of feedback directly.

### Adaptation and attention-based accounts

Two alternatives to the predictive processing interpretations outlined above warrant consideration. Predictive processes are frequently conflated with neural adaptation and attention (reviews: Alink & Blank, 2021; Feuerriegel et al., 2021), but these are arguably unlikely explanations here, at least in their basic form. First, with regard to adaptation, we note that all stimuli appeared equally often, both as expected and unexpected stimuli. Second, the primary analysis contrasts unexpected stimulus trials with different amounts of high-level surprise and does not depend on contrasts of expected compared to unexpected inputs. Combined, these design features rule out simple adaptation effects.

Another alternative is that surprising stimuli capture attention and/or increase general cortical arousal, which subsequently amplifies neural responses (Alink & Blank, 2021). In its simple form, this account suggests that a surprising event increases attention or arousal non-specifically, thereby enhancing responses across visual cortex. Two observations argue against this interpretation. First, a global alerting or arousal response should follow any kind of surprise, and especially task-relevant and semantic surprise, yet here we find that responses only scaled in proportion to high-level *visual* surprise. Second, a global arousal signal would predict a common gain change across visually responsive regions, whereas the observed pattern was a dissociation; i.e., the V1 self-connection became less inhibitory while the LOC self-connection became more inhibitory, and the modulation of feedback coupling was confined to a single edge (HVC→LOC). An unspecific increase in attention or arousal is unable to produce the opposite pattern of gain changes at different levels of the hierarchy we observed here. However, a more selective version of the attention account, in which attention selectively modulates neural responses relative to high-level surprise, is, in our data, empirically indistinguishable from predictive processing accounts that formalize attention as the optimization of precision (Feldman & Friston, 2010), and the neuromodulatory route we discussed above for the V1 gain modulation could implement such selective attention.

In sum, neither adaptation nor unspecific attention or arousal can account for the observed results, because no single global signal is likely to produce gain changes of opposite sign at different levels of the hierarchy. We therefore interpret the data as reflecting two processes, one gain increase at the earliest stages of cortical visual processing (V1 self-connection), plausibly neuromodulatory in origin or routed via subcortical areas, and a directed change in coupling between higher visual areas (HVC→LOC).

### Limitations

We close by summarizing the main limitations of this study, most of which were noted above. First, the modulation of HVC→LOC and the modulation of the LOC self-connection were not independently identified. Thus, the analysis supports a coupled change in the drive to LOC but cannot cleanly delineate between increased feedback and increased local self-inhibition as independent components.

Next, the absence of surprise modulated feedback to V1 is limited to the modeled visual cortical network. Thus, while the data show that surprise did not modulate the strength of cortico-cortical feedback from LOC or HVC to V1, the model fails to show where the V1 gain change originates. Adding a subcortical node, such as the pulvinar (Furutachi et al., 2024; Kanai et al., 2015), is a logical next step. We chose not to pursue this option, because pulvinar signals appeared inadequate (S7 Fig) for reliable time-series extraction in this dataset, which was acquired with 2 mm isotropic voxels and with parameters optimized for cortical sources. Future work with fMRI at higher field strength, or analyses optimized for subcortical signal-to-noise ratio, might be better suited to address the possibility of a subcortical route of high-level visual surprise signaling. Moreover, extending the network to frontal and parietal nodes, where surprise modulates responses in other paradigms (Ferrari et al., 2022; Loued-Khenissi et al., 2020), is an equally promising avenue for future work to uncover potential pathways of high-level surprise to early visual cortex.

Finally, surprise was quantified using a DNN-derived metric. This approach inherits assumptions about shared representational geometry and raises questions about DNN representations in general. We note that late layer (e.g. layer 8) representations from the DNN utilized here correlate reliably with neural responses, in particular in HVC, across stimulus sets and datasets (Mehrer et al., 2021; Richter et al., 2024; Richter, Pena, et al., 2025). Moreover, the present results should not be seen as claims about that particular layer or network, but about high-level visual surprise in general. Indeed, analyzing neighboring layers gave comparable results in the original study (Richter et al., 2024), suggesting that results are robust to small changes in the exact network layer from which surprise distances are extracted, but rather are contingent on the differences between early and later layer representations. That said, as with any model-based analysis, a superior feature model could in principle yield a different or more nuanced result.

### Conclusions

Using DCM and a trial-wise index of high-level visual surprise, we find that surprise reshapes effective connectivity across the visual hierarchy in at least two ways. Between higher visual areas, it withdraws the net inhibitory feedback that HVC exerts over LOC, consistent with a directed communication of revised predictions at a level of the hierarchy where the relevant high-level visual features are best represented. At the earliest stages of visual cortical processing, high-level visual surprise increases the gain of V1, without any evidence of modulated cortico-cortical feedback pathways into V1 from either LOC or HVC. High-level surprise therefore does not appear to simply cascade down the visual cortical hierarchy. Instead, our data suggest that the response of early visual cortex to high-level surprise has a distinct effective connectivity signature, in line with a gain-control mechanism, possibly delivered via nodes outside of modeled ventral visual areas. Future work is needed to determine where this signal originates and whether it can be described as a change in precision, a broadcasted surprise signal, neuromodulatory gain control, or another distinct mechanism for signaling visual surprise.

## Materials and Methods

### Participants, paradigm and data acquisition

We re-analyzed a previously published fMRI dataset (Richter et al., 2024), comprised of 33 healthy adult participants (21 female, age 23.8 ± 4.5 years, mean ± SD) after exclusions described in the original paper. On each trial a letter cue was presented for 500 ms, followed by a full-color object image for 500 ms, and then an intertrial interval averaging 5,000 ms (range: 3,000-12,000 ms). Each participant saw eight letter cues and object images. Each cue was associated with one image, which was seven times more likely to follow its associated cue than any of the other seven images. The same images therefore appeared both as expected and as unexpected stimuli, with expectation status contingent only on the preceding cue. Cue-image pairings and the set of eight images differed across participants and were drawn from a pool of 213 images, so results do not depend on specific images or cue-image pairs. On each trial participants classified the image as animate or inanimate by button press or withheld responses when the cue was a vowel, constituting a no-go trial (no-go trials were modeled but not analyzed). Participants completed eight runs, across two sessions, with each run comprised of 128 trials (56 expected, 56 unexpected, 16 no-go). Functional images were acquired at 3T with a whole-brain T2*-weighted multiband-6 sequence (TR/TE = 1,000/34 ms, 66 slices, 2 mm isotropic voxels). For additional details of the stimuli, procedure, paradigm, and acquisition parameters see: Richter et al. (2024).

### fMRI preprocessing

MRI data were preprocessed with fMRIPrep 22.1.0 (Esteban et al., 2019); a more detailed description of the preprocessing pipeline is provided in Richter et al. (2024). In brief, each participant’s T1-weighted image was corrected for intensity non-uniformity, skull-stripped and segmented into gray matter, white matter and cerebrospinal fluid (CSF), and cortical surfaces were reconstructed with FreeSurfer 7.2.0 (Dale et al., 1999). The T1-weighted image was normalized to the MNI152NLin2009cAsym template (Fonov et al., 2009) by nonlinear registration with ANTs 2.3.3 (Avants et al., 2008). For each of the eight runs of the main task, a BOLD reference image was computed from the single-band reference, head motion was estimated with MCFLIRT (Jenkinson et al., 2002), and slice-timing correction was applied with AFNI’s 3dTshift (Cox & Hyde, 1997), referenced to the middle of the slice acquisition window. The BOLD reference was co-registered to the T1-weighted image using boundary-based registration with six degrees of freedom (Greve & Fischl, 2009). Head-motion correction, co-registration and normalization were applied in a single resampling step to MNI152NLin2009cAsym space. Of the confound time series estimated by fMRIPrep, our analyses used the six head-motion parameters, framewise displacement (Power et al., 2014), the mean CSF and white-matter signals, and the discrete cosine regressors (128 s cut-off) for high-pass filtering. Further processing was performed in SPM12: the first five volumes of each run were discarded and the data were spatially smoothed with a 5 mm FWHM Gaussian kernel.

### Quantification of surprise

We quantified trial-wise surprise as the representational distance between an unexpected seen image and the image that was expected given the cue. In brief, we extracted image representations from AlexNet (Krizhevsky et al., 2012) trained on ecoset (Mehrer et al., 2021) and computed the pair-wise dissimilarity between all images in terms of correlation distance. We then averaged the resulting dissimilarity matrices across ten randomly initialized network instances (Mehrer et al., 2020). As validated in the original study (Richter et al., 2024), we used layer 8 (final layer before the softmax) as the high-level visual and layer 2 as the low-level visual feature space model. Three additional metrics served as controls, using (1) the semantic dissimilarity between the category words describing the two images, derived from word2vec (Mikolov, Chen, et al., 2013; Mikolov, Sutskever, et al., 2013) pretrained on the Google News corpus; (2) the binary animacy mismatch between the two images, indexing surprise along the task-relevant dimension; and (3) the layer 8 distance from an untrained but otherwise identical DNN, thereby controlling for contributions of the network architecture and stimulus set. All five metrics were defined on unexpected trials only and were z-scored. Visualization of the DNN features can be found in Richter et al. (2024).

### Parametric surprise GLM

To replicate the original results (Richter et al., 2024) and to establish which surprise metrics modulate visual cortical responses using our analysis pipeline, we first fitted a voxel-wise GLM with all surprise metrics outlined above as parametric modulators. Each participant’s runs were concatenated. We modeled three conditions (expected, unexpected and no-go) as 0.5 s events, with onset and duration corresponding to the image presentation. Regressors were convolved with SPM’s canonical hemodynamic response function without derivatives (microtime resolution of 16, onset bin 8), and serial correlations were modeled using an AR(1) model. Nine nuisance regressors were added including the six standard motion parameters, framewise displacement, as well as CSF and white-matter signals (derived by fMRIPrep). Additionally, the per-run cosine regressors and seven run indicators were added to the design matrix.

At the group level, we used separate one-tailed contrasts to test for positive and negative effects using a cluster-forming threshold of *p* < 0.001 (uncorrected) with a cluster-level FWE correction at *p*_FWE_ < 0.05. In addition to the whole brain analysis, we performed ROI analyses, by extracting each participant’s mean parameter estimate within the individual ROI masks. We used two masks, which were both anatomically and functionally defined: one fixed-size bilateral mask (300-voxel), as distributed with the published dataset (Richter et al., 2024), and VOI masks for each participant as used in the DCM analysis (see *Regions of interest and time-series extraction* below; Fig 2B). Each metric was tested against zero using a one-sample t-test. P values were FDR-corrected (Benjamini & Hochberg, 1995) for the five contrasts within each region.

### First-level model for DCM

Following the results of the above-described GLM analysis, we performed a second first-level GLM, identical in setup to the previous one, but including only high-level visual surprise (layer 8) as parametric modulator. This GLM provided the input and time series for the DCM analysis. The modulator was orthogonalized with respect to the unexpected main effect, which here was equal to mean-centering it across unexpected trials. Therefore, the unexpected regressor explained the response to an unexpected image of average surprise, while the modulator captured deviations from this average (Mumford et al., 2015). Consequently, any modulations in the DCM analysis (B matrix) indexed how coupling changed with surprise relative to an average unexpected event, and not the binary difference between unexpected and expected events, which may reflect generic arousal effects instead of feature-specific prediction errors. Thus, our results speak to how surprising a stimulus was and not whether it was expected.

### Regions of interest and time-series extraction

Three regions were modeled in the DCM analysis: V1, as an early visual area, object-selective LOC, as an intermediate visual area, and HVC, representing a higher visual cortex, primarily consisting of temporal occipital fusiform cortex. We defined the ROIs in each participant using a combination of anatomical and functional criteria (Stephan et al., 2010). In brief, we used the participant-specific anatomical masks as distributed with the dataset (Richter et al., 2024) to obtain V1, LOC and HVC. Small holes in each mask were closed, voxels shared between these masks were removed, and each mask was eroded to voxels at a minimum 8 mm away from any neighboring mask to avoid overlap between neighboring ROIs. VOI spheres (6 mm radius) were placed within these eroded anatomical masks, with the sphere center selected functionally from the effects-of-interest F-contrast of the first-level DCM GLM. This contrast included the three DCM inputs (expected and unexpected trials, as well as the surprise modulator), thereby mostly indexing stimulus-evoked activation. To ensure that the modeled network only contained intrahemispheric connections (i.e. to avoid cortical networks spanning across hemispheres), all three VOIs of an individual participant had to be placed in the same hemisphere. Because participants saw different stimuli and differed in their functional anatomy, we selected the hemisphere with the larger stimulus activation across the three regions per participant; specifically, the sum of the mean F statistics within the eroded anatomical masks. Within the selected hemisphere, a 6 mm sphere was then centered on the F-contrast peak within each ROI mask. The first eigenvariate of all voxels within the sphere that exceeded *p* < 0.05 (uncorrected) for the F-contrast and fell within the participant’s brain mask (Fig 2B; S1 Fig; S2 Table) was extracted. The eigenvariate was adjusted to the F-contrast, thereby removing variance of no interest, such as no-go trials and confounds, while retaining the variance modeled by the DCM analysis. Importantly, our VOI selection thereby selects the most stimulus-driven, not most surprise sensitive voxels, in each anatomical ROI – a control analysis targeting the most surprise sensitive voxels was performed as well (see Control analyses below) and is reported in S4 Fig.

### DCM model specification

The core of our work was to investigate how high-level surprise is processed within the visual stream through modulation of within- and/or between-area connectivity. We hypothesized that two non-mutually exclusive mechanisms could account for the effects of surprise: surprise may elicit changes in regional gain, as a proxy for changes in precision, and/or regulate the propagation of predictions and prediction errors through forward and feedback interareal connections. To test this, we used dynamic causal modelling (DCM; Friston et al., 2003) and parametric empirical Bayes (PEB; Friston et al., 2016). This approach was specifically chosen over functional connectivity or other effective connectivity analyses because it allows these alternative mechanisms to be tested within the same generative model.

DCM is a Bayesian framework that explains how changes of neural activity are caused by experimental inputs and effective connectivity within or among a set of brain regions of a pre-specified network. Here, we focused our investigation on the visual network, including areas at different levels of abstraction in the visual hierarchy. According to DCM, the following equation estimates the change in neural activity over time (*ż*) due to experimental conditions:

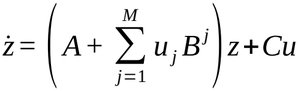

where *u* stands for each experimental input stimulus and *j* for experimental conditions and/or their parametric modulators. The A matrix represents the average connectivity within and between regions throughout the experiment, given mean-centered inputs (Zeidman, Jafarian, Corbin, et al., 2019). The C matrix represents the sensitivity of each modeled region to the driving input stimuli (*u*). The B matrix shows condition-specific modulation of the average connectivity described in the A matrix.

DCM parameters inform about connectivity through both their absolute value, reflecting connectivity strength, and their sign. The interpretation of sign and strength differs between intrinsic (self-connections) and extrinsic (between-regions) parameters. Self-connections represent regional post-synaptic gain through unitless log scaling parameters that scale up or down the default value of −0.5 Hz (Zeidman, Jafarian, Corbin, et al., 2019). Because self-connections are intrinsically inhibitory, a positive parameter corresponds to an increase in the regional inhibition, and therefore to a reduction in responsivity to incoming inputs. Between-regions parameters represent the rate of change, in Hz, in the activity of a “target” region caused by activity in a “source” region. For extrinsic connections, positive and negative values indicate excitatory and inhibitory inter-areal influences, respectively.

For each participant, we specified a bilinear, one-state, deterministic DCM with the three regions and three inputs (expected, unexpected and the surprise modulator; Fig 3A), with an echo time of 0.034 s, slice-timing delays (Kiebel et al., 2007) of TR/2 for all regions (matching the microtime onset bin), mean-centered inputs and no non-linear (D) term. The inputs were taken from the first-level at microtime resolution, such that each event was a 0.5 s boxcar (image duration) and the parametric modulator was the high-level surprise metric per trial. Thus, our DCM setup corresponds to the recommended standard DCM for fMRI (Zeidman, Jafarian, Corbin, et al., 2019), with one neural state per region and coupling that changes linearly with the modulatory input, thereby also mirroring the linear parametric modulation by surprise tested in the GLM.

For our model, in the *A matrix* we specified a fully connected model including bidirectional connections between all brain regions and self-connections. In the *C matrix*, we specified the two experimental conditions (expected and unexpected trials) as exogenous drives entering the network through the earliest region of visual processing; i.e., the V1, following the functional anatomy of the visual hierarchy. This a priori constraint ensured that the modeled system reflects a hierarchical organization, key to the present investigation, and in line with prior work (Kok, Rahnev, et al., 2012; Tao et al., 2026). We reasoned that high-level surprise is not a property of the stimulus itself, but rather a quantity that emerges from the comparison between sensory input and predictions. We therefore modeled its effects as modulatory, specifying them in the B matrix. Here, we allowed surprise to modulate both within and between-area connectivity, and alternative hypotheses regarding the mechanisms through which surprise modulates visual processing were then disambiguated at the group level using PEB. The *B matrix* slices of the expected and unexpected inputs were fixed at zero, so that these inputs acted only as drivers, and all nine connections modulated by the surprise parametric modulator were free parameters. Modulation acts inside the exponential; i.e., the self-connection at surprise level *u* is −0.5·exp(A + *u*·B), such that a change of one standard deviation (SD) in surprise rescales self-inhibition multiplicatively by exp(B) (Zeidman, Jafarian, Corbin, et al., 2019). We report self-connections both as the estimated log-scaling parameters and as the implied effective self-connections in Hz.

The hemodynamic model (Buxton et al., 1998; Friston et al., 2000; Stephan et al., 2007), as implemented in SPM12, comprises a transit time per region, as well as a rate of signal decay (κ) and a ratio of intra- to extravascular signal (ε), which are shared across regions. All three were estimated as log-scaling parameters of SPM’s prior expectations (transit time = 2 s, κ = 0.64 Hz, ε = 1), each with a prior variance of 1/256 (Zeidman, Jafarian, Corbin, et al., 2019). SPM12 defaults were used for all priors, including the hemodynamic priors.

### DCM estimation: PEB analysis

Subject-level DCMs were inverted using variational Laplace (Friston et al., 2007), yielding posterior expectations and covariances of the parameters, as well as the free-energy approximation of the log model evidence. To estimate DCM parameters at the group level, we used PEB (Friston et al., 2015, 2016; Zeidman, Jafarian, Seghier, et al., 2019), a hierarchical Bayesian approach that accounts for the subject-specific uncertainty over parameter estimates (i.e., the parameters’ covariance matrix). Each PEB model comprised a single group-mean regressor, one random-effects precision component per parameter and SPM’s default priors. Following recommendations by Zeidman, Jafarian, Seghier, et al. (2019), we estimated separate PEB models for the A and B parameters. Bayesian model reduction (BMR; Friston et al., 2016; Friston & Penny, 2011) was then applied to identify the optimal model explaining the observed time series through a greedy search. BMR starts from a “fully connected” PEB model to generate reduced models in which specific parameters are switched off by imposing shrinkage priors. Importantly, these reduced models can be evaluated without re-estimating the full model from the original data, allowing efficient comparison of a large number of candidate models. This scheme identifies parameters that contribute to model evidence and prunes away those that do not. Finally, instead of choosing one winning model, we took the Bayesian model average (BMA) to average the parameters from the models of the final search iteration, weighted by models’ posterior probabilities (Penny et al., 2010; Zeidman, Jafarian, Seghier, et al., 2019). The posterior probability (Pp) of a parameter was computed as the summed posterior probability of models including the parameter. Note that parameters pruned during earlier iterations were not part of this model set and were assigned Pp = 0. For each parameter, we report the model-averaged posterior expectation, its 90% credible interval (expectation ± 1.645 SD of the model-averaged posterior) and Pp. We tabulate all parameters without inclusion threshold. For interpretability, we also converted Pp to Bayes factors, BF = Pp/(1 − Pp), assuming equal prior probability for models with and without the parameter, and use qualitative labels to describe the evidence using the categories proposed by Kass and Raftery (1995); i.e. BF 3 to 20 (Pp ≈ 0.75 to 0.95) is positive evidence, BF 20 to 150 (Pp ≈ 0.95 to 0.993) is strong evidence, and BF > 150 (Pp > 0.993) is very strong evidence.

### Pre-specified model comparison

In addition to the automatic search, we compared 21 pre-specified model architectures of the surprise modulation (S3 Fig; S6 Table). The model space was designed a priori to capture the main routes by which high-level surprise may propagate through the visual hierarchy. Surprise can propagate feedforward, feedback or bidirectionally, and (1) be limited to the connections between LOC and HVC, (2) propagate along the full hierarchy (i.e., additionally between LOC and V1), or (3) spread along the full hierarchy including the skip connection between HVC and V1. Models of the third type only included modulated feedback (HVC→V1) or bidirectional connections, as high-level visual surprise exclusively feeding forward from V1 to HVC seemed a priori unlikely. This yielded eight model architectures. Each of these architectures, as well as a control model without any modulated extrinsic connection, was specified with and without modulation of all three self-connections (i.e., local gain changes), thus yielding 18 models. Finally, three models were designed to test whether surprise may reach V1 through a route outside the modeled network. These models combined feedforward, feedback or bidirectional propagation limited to the connections between LOC and HVC with a modulation of only the V1 self-connection. Surprise could thus change V1 gain, while no modulated connection relayed it to V1. The evidence for each model was obtained by Bayesian model reduction of the PEB model of the B parameters, assuming equal prior probability for all models.

To further test whether surprise reached V1 via modulated cortical feedback, we grouped the models into three families (Penny et al., 2010) according to how surprise could modulate V1 (S3B Fig): (1) ‘Feedback to V1’ (8 models), in which surprise modulated feedback from LOC to V1 and, in some models, also from HVC to V1; (2) ‘V1 gain only’ (8 models), in which surprise modulated the V1 self-connection but not the connections into V1, comprising the three V1-self-only models described above and the five models with all self-connections modulated and no modulated feedback into V1; and (3) ‘V1 unmodulated’ (5 models), in which neither the V1 self-connection nor any connection into V1 was modulated. Families were compared under equal prior probability per family. Because the first family comprises models both with and without modulation of the V1 self-connection, we additionally compared individual models of interest directly, computing Bayes factors from their log evidences *F* as BF = exp(*F*_1_ − *F*_2_) (S6 Table).

### Net coupling as a function of surprise

In addition to the Ep, we report the modulation by surprise as net coupling; i.e., the effective connectivity of the fitted model with the modulator at a given surprise level *u* (Zeidman, Jafarian, Corbin, et al., 2019), computed as A + *u*·B for extrinsic connections and −0.5·exp(A + *u*·B) for self-connections, with *u* expressed in SDs of surprise. Note that here *u* = 0 corresponds to an unexpected image of average surprise and not to the absence of surprise. The point estimates and variances from the Bayesian model averages of the A and B PEB models were used, such that net coupling is a re-expression of the reported estimates (Fig 3D; S5 Table). Because the two PEB models were estimated separately, we computed the variance as Var(A) + *u*^2^·Var(B), ignoring their covariance. Intervals for self-connections were obtained by transforming the bounds of the log-scale interval through −0.5·exp(·), which reverses their order. Probabilities for net coupling, such as the probability that net coupling is positive, are marginal posterior probabilities under a Gaussian approximation. They are therefore not model-evidence quantities and not comparable with Pp.

### Diagnostics

Participant-level diagnostics followed standard DCM practices (Zeidman, Jafarian, Corbin, et al., 2019) and comprised (1) the percentage of variance explained, which should exceed ~10%; (2) the largest absolute extrinsic connection, with values below 1/8 Hz suggesting a failed inversion or noisy data; and (3) the number of average-connectivity parameters whose 90% credible interval excluded zero, i.e. parameters informed by the data. No participant was excluded based on fit quality, because PEB down-weights participants with uncertain parameter estimates (Zeidman, Jafarian, Seghier, et al., 2019), and excluding such participants is unnecessary (Zeidman, Jafarian, Corbin, et al., 2019). Additionally, we provide the correlation between the observed and predicted time series per VOI and the percentage of VOI variance captured by the first eigenvariate. Observed and predicted time series (first 200 volumes) for the first six participants are depicted for visual inspection (S5 Fig). We also assessed whether the fitted model reproduced the responses per VOI. To this end, we epoched the observed and predicted regional time series from 2 s before to 12 s after image onset, averaged them per participant and condition (expected, unexpected), and then averaged across participants. Additionally, to assess whether the model reproduced the surprise gradient, we scaled each participant’s observed and predicted regional time series by the same constants (the mean and SD of the observed epochs, pooled across all epoch samples), so that both are expressed in the same units, and regressed them at each peri-event time point on the z-scored surprise values of the unexpected trials. The resulting slopes, which express the change in response as a function of surprise at each time point, were then averaged across participants.

Finally, we examined posterior parameter correlations, which can reveal that the data constrained some parameters only in combination. Parameters with similar (or opposite) effects on the data are partly redundant and thus show posterior correlations (Daunizeau et al., 2011). Group-level correlations among A parameters and among B parameters were obtained from the posterior covariance of the respective PEB model. Correlations between A and B parameters, as well as the within-participant correlations of the hypothesis-relevant parameter pairs, were computed from each participant’s posterior covariance and then averaged across participants.

### Control analyses

We performed four control DCM analyses, each adjusting one aspect of the primary analysis. First, we centered the VOI spheres on each participant’s peak of the surprise-modulator t-contrast of the first-level DCM GLM, searched within 8 mm of the group-level peak (Zeidman, Jafarian, Corbin, et al., 2019). The group-level peak was the maximum of a one-sample t-test across the participants’ modulator contrasts, within the union of all participants’ eroded masks of the respective region and hemisphere. The hemisphere and the selection of voxels within each sphere remained as in the primary analysis. Second, we halved the prior variance of the hemodynamic parameters (i.e., the three transit times, κ and ε) from 1/256 to 1/512, thereby shrinking their estimates towards the prior expectations. Third, we placed all VOIs in the left hemisphere instead of allowing between-subject differences in hemisphere selection. Fourth, we excluded participants with any hemodynamic estimate more than 3 SD from the group mean (S7 Table). This rejected one participant as an outlier, whose LOC transit time (5.46 s) also lay far outside the physiologically plausible range. No other hemodynamic estimate deviated more than 2.8 SD from the group mean. Many participants did show shorter LOC or HVC transit times than the prior expectation of 2 s. This reflects a group-level trend, possibly because these regions receive their input only via V1, which we also addressed in the second control analysis.

### Pulvinar signal-quality assessment

Pulvinar is an obvious candidate for a subcortical source of the V1 modulation (Kanai et al., 2015), given the absence of surprise-modulated cortico-cortical feedback to V1 in our DCM results. However, we were also concerned about MR signal quality in pulvinar, given anatomical and functional MR sequence constraints. Therefore, we assessed whether pulvinar could reasonably be added to the network in a supplementary analysis. To this end, we derived an anatomical pulvinar mask per participant using FreeSurfer’s (Dale et al., 1999) thalamic nuclei atlas (Iglesias et al., 2018). We performed an ROI analysis in this pulvinar mask using the parameter estimates from the five surprise parametric modulator GLM (see: *Parametric surprise GLM*). In addition, we used two signal-quality metrics to compare pulvinar with visual cortical ROIs (V1, LOC, HVC), but using their unconstrained anatomical masks without functional refinement. First, we assessed the ratio of the session-constant parameter estimate to the residual standard deviation, averaged over voxels surviving the SPM analysis mask. This metric essentially indexed the signal to noise ratio of the data the GLM was fitted to. Second, we extracted the mean F statistic for the contrast over the three condition main effects, which indexes whether the general stimulus response was detectable in the region at all (S7 Fig).

### Software and data availability

MRI data were preprocessed using fMRIPrep 22.1.0 (Esteban et al., 2019). Additional preprocessing, GLM and DCM analyses were performed using SPM12 (r7771) in MATLAB (The MathWorks, Inc., Natick, Massachusetts, United States, RRID:SCR_001622). Analysis code, derived data and other outputs will be made available upon publication in a peer-reviewed journal. The fMRI dataset, stimuli and representational dissimilarity matrices are available from the Radboud Data Repository: https://doi.org/10.34973/8e49-2012 for more details see: Richter et al. (2024).

## Acknowledgements

This work was supported by the Marie Skłodowska-Curie Grant “PreVision” (Project 101147241) awarded to D.R. and grant PID2022-138940NB-I00, funded by MCIN/AEI/10.13039/501100011033 and FEDER, awarded to M.R. The Mind, Brain and Behavior Research Center has been recognized as Unidad de Excelencia María de Maeztu, a distinction awarded by the Spanish State Research Agency for the period April 2024 – March 2030; Grant CEX2023-001312-M funded by MCIU/AEI/10.13039/501100011033. F.B. is supported by a Human Frontier Postdoctoral Fellowship (LT0002/2024-L). K.F. is supported by funding from the Wellcome Trust (Ref: 226793/Z/22/Z). The funders had no role in study design, data collection and analysis, decision to publish, or preparation of the manuscript.

## Contributions

D.R.: conceptualization, formal analysis, funding acquisition, investigation, methodology, project administration, resources, software, validation, visualization, writing – original draft, writing – review & editing.

F.B.: methodology, validation, writing – original draft, writing – review & editing.

K.F.: writing – review & editing.

M.I.G.: conceptualization, writing – review & editing. M.R.: conceptualization, funding acquisition, supervision, writing – review & editing.

## Declaration of Interests

The authors declare no competing interests.

### Declaration of Generative AI in the Writing Process

A large language model (Claude, Anthropic) was used to edit and revise the language and presentation of this document. It was *not* used to generate scientific ideas, results, or interpretations. After using this tool, the authors reviewed and edited the content and take full responsibility for the content of the publication.

## Supporting Information

**S1 Fig.**
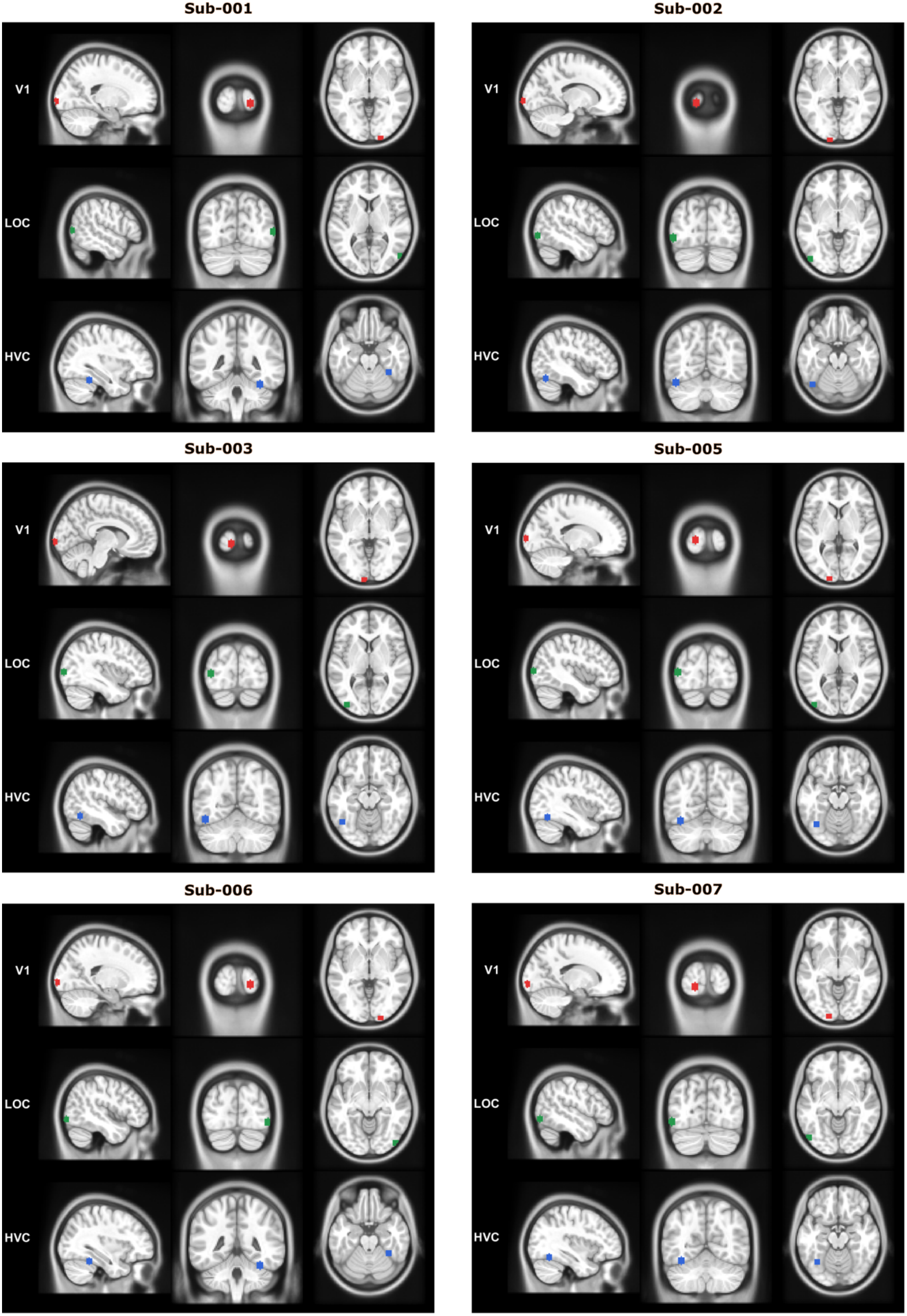
Volume of interest placement for six example participants. Sphere locations of the first six participants in the dataset, rendered on the MNI template. Also see S2 Table for VOI coordinates per participant. Additionally, visualizations of VOI spheres for all participants (*n* = 33) can be found here: https://osf.io/uw3be/overview?view_only=c02f25ce7b684f0b98b8304c7ffa7195

**S2 Fig.**
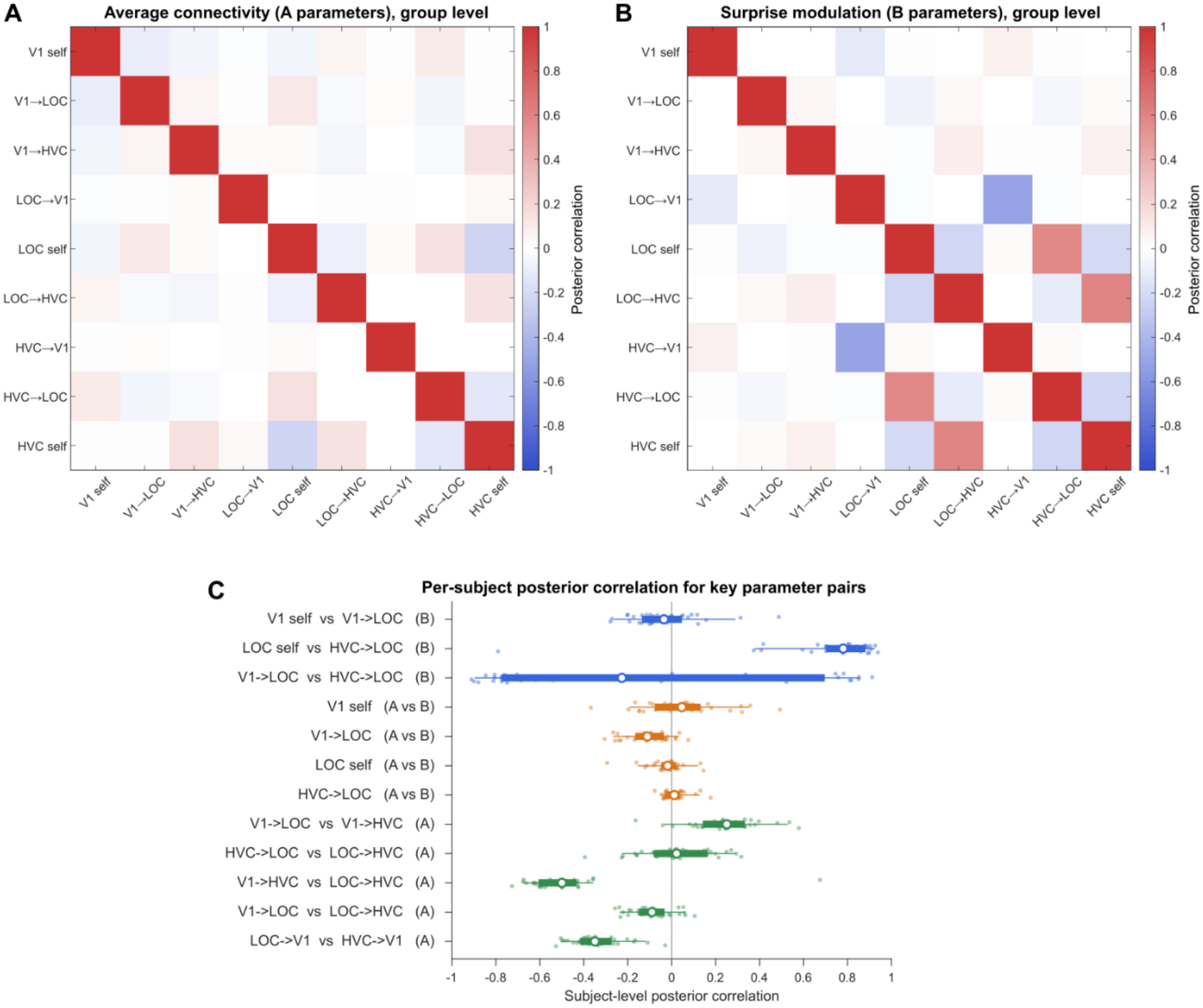
Posterior parameter correlations. **(A)** Group-level posterior correlations among the average connectivity parameters (A matrix). **(B)** Group-level posterior correlations among the surprise modulation parameters (B matrix). **(C)** Participant-level posterior correlations (Fisher-z mean) for the hypothesis-relevant parameter pairs. Note: correlations at the subject level (C) can be substantial for parameter pairs that are uncorrelated at the group level (A, B).

**S3 Fig.**
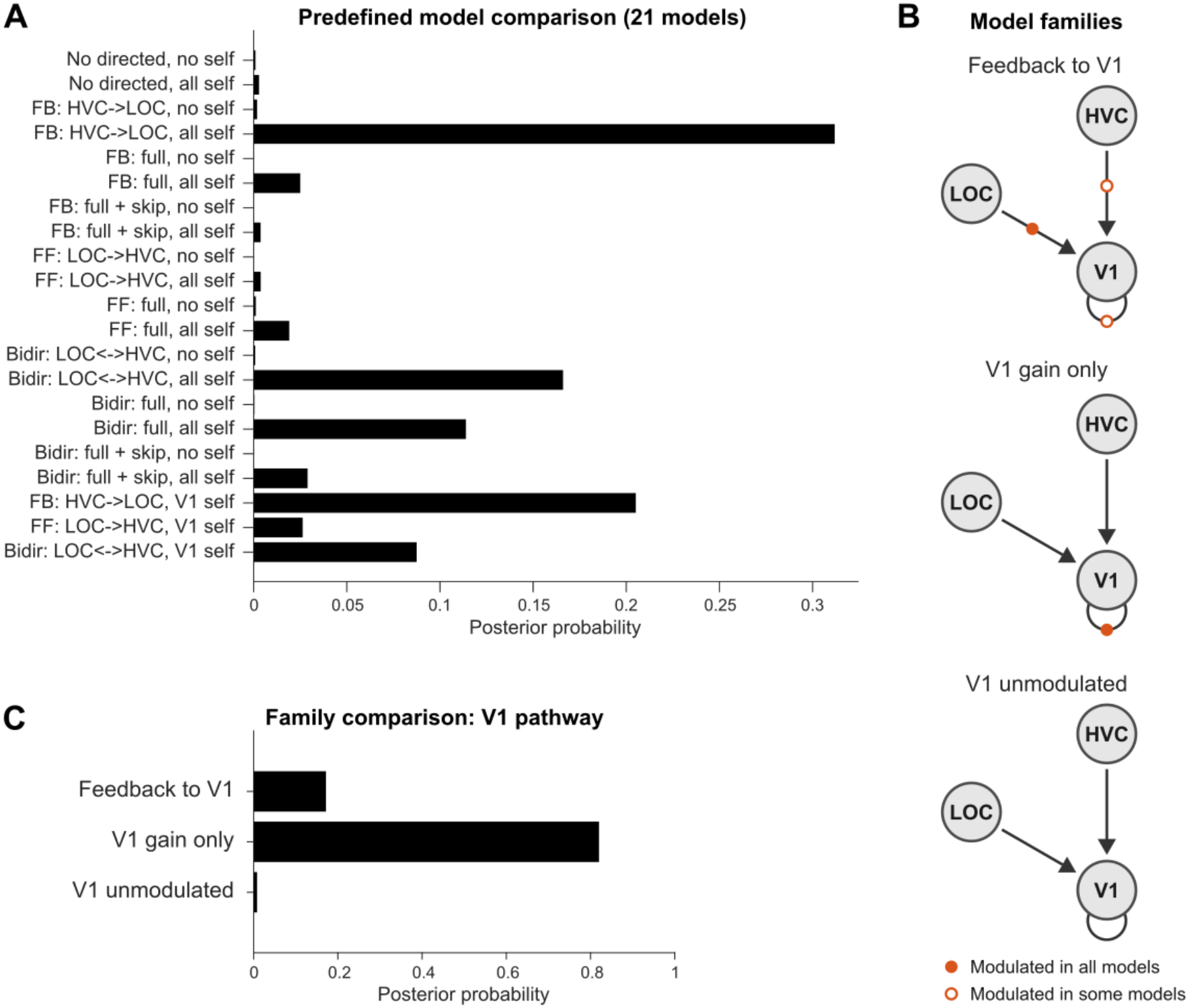
Pre-specified model comparison. **(A)** Posterior probabilities of the 21 pre-specified models. FB, feedback; FF, feedforward; Bidir, bidirectional; full, along the hierarchy from V1 via LOC to HVC; + skip, additionally the connection(s) between HVC and V1; no directed, no modulated connection between regions. For the modulated connections of each model see S6 Table. No single model dominated (best model Pp = 0.31), and the configuration returned by the automatic search was not among the pre-specified models. **(B)** Model families, defined by how surprise modulates V1. The icons show, for each family, the V1 self-connection and the feedback connections from LOC and HVC into V1. The remaining connections, whose modulation varies across models within each family, are omitted for clarity here. Orange dots mark connections modulated by surprise, with filled dots denoting modulation in all models of the family and open circles modulation in some models. Connections without a dot were not modulated in any model of the family. *Feedback to V1* (8 models): surprise modulates feedback from LOC to V1, in some models also from HVC to V1, with or without modulation of the V1 self-connection. *V1 gain only* (8 models): surprise modulates the V1 self-connection, i.e. V1 gain, but no connection into V1. *V1 unmodulated* (5 models): surprise modulates neither the V1 self-connection nor any connection into V1. **(C)** Family posterior probabilities, compared under equal prior probability per family. The *V1 gain only* family was favored (Pp = 0.82) over *Feedback to V1* (Pp = 0.17; BF ≈ 4.8), and *V1 unmodulated* was effectively ruled out (Pp = 0.01). The V1 response to surprise is therefore best explained by a change in V1 gain that is not relayed by modulated feedback from LOC or HVC. As V1 is unlikely to compute high-level surprise itself, this points to a source outside the modeled network driving the gain change.

**S4 Fig.**
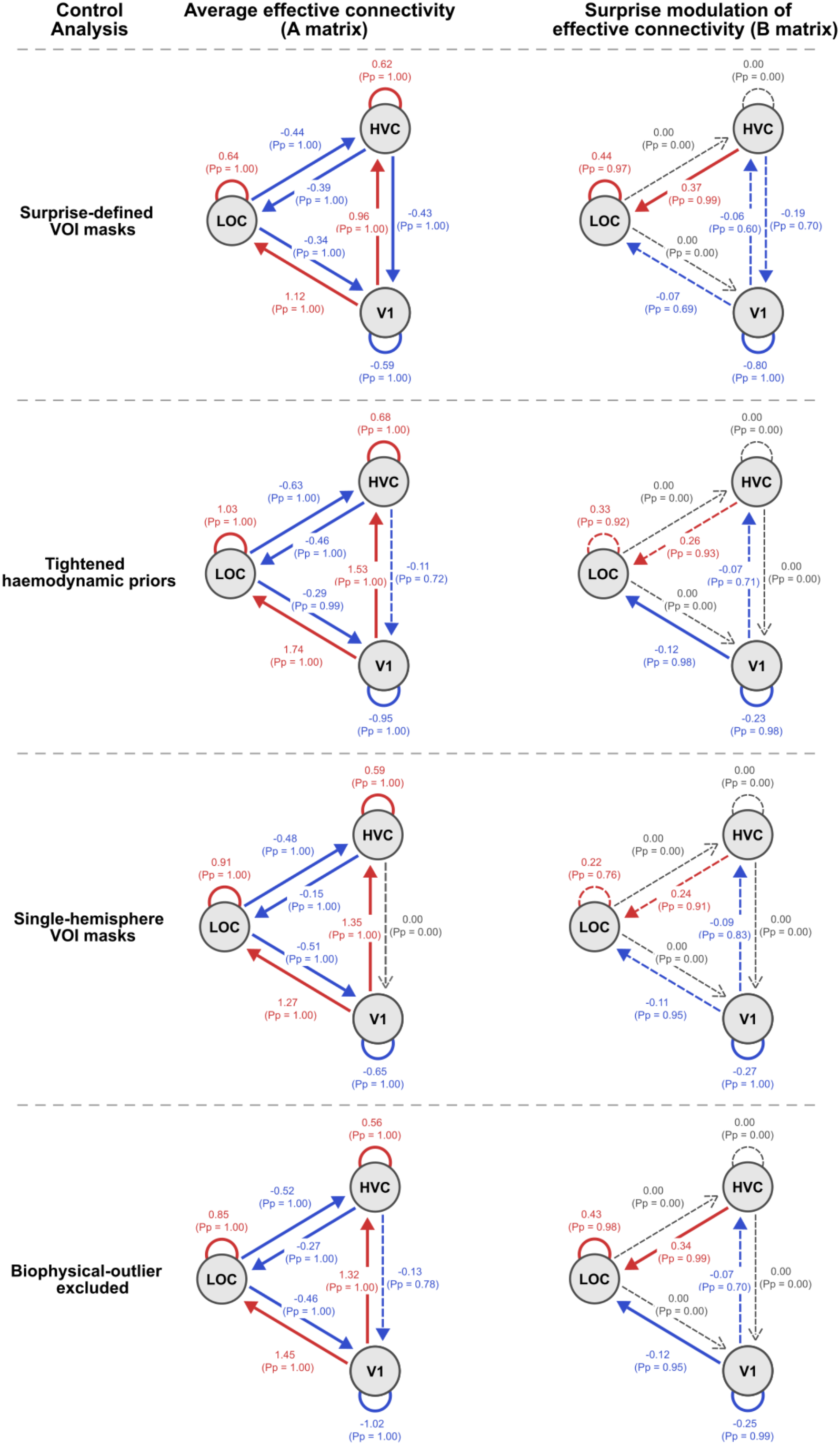
DCM control analyses. Average and surprise-modulated connectivity for each control analysis: surprise-defined volumes of interest, tightened hemodynamic priors, single-hemisphere (left) volumes of interest, and hemodynamic outlier exclusion.

**S5 Fig.**
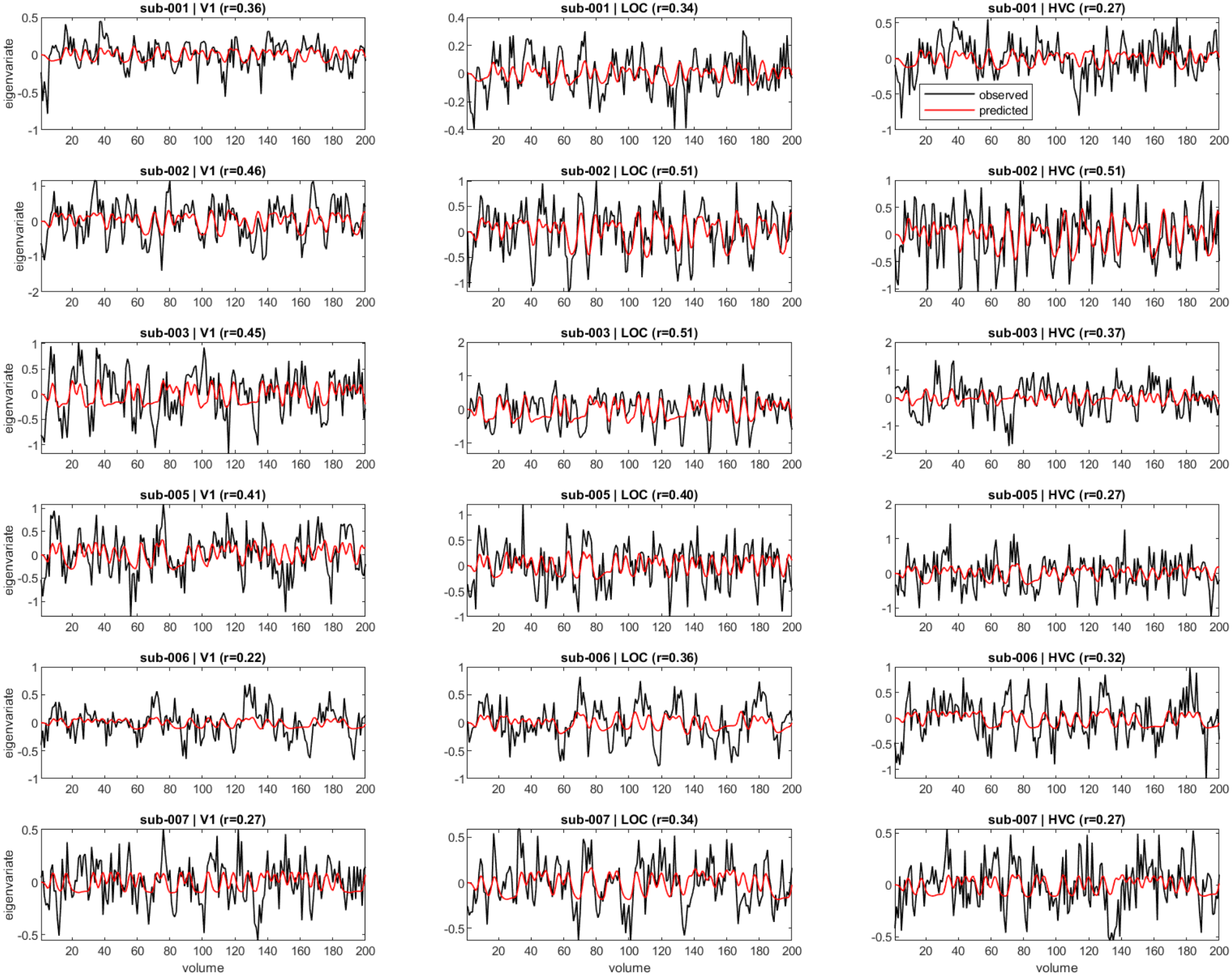
Posterior predictive fit. Observed and model-predicted (main DCM analysis) regional eigenvariates for the first 200 volumes of the first six participants in the dataset.

**S6 Fig.**
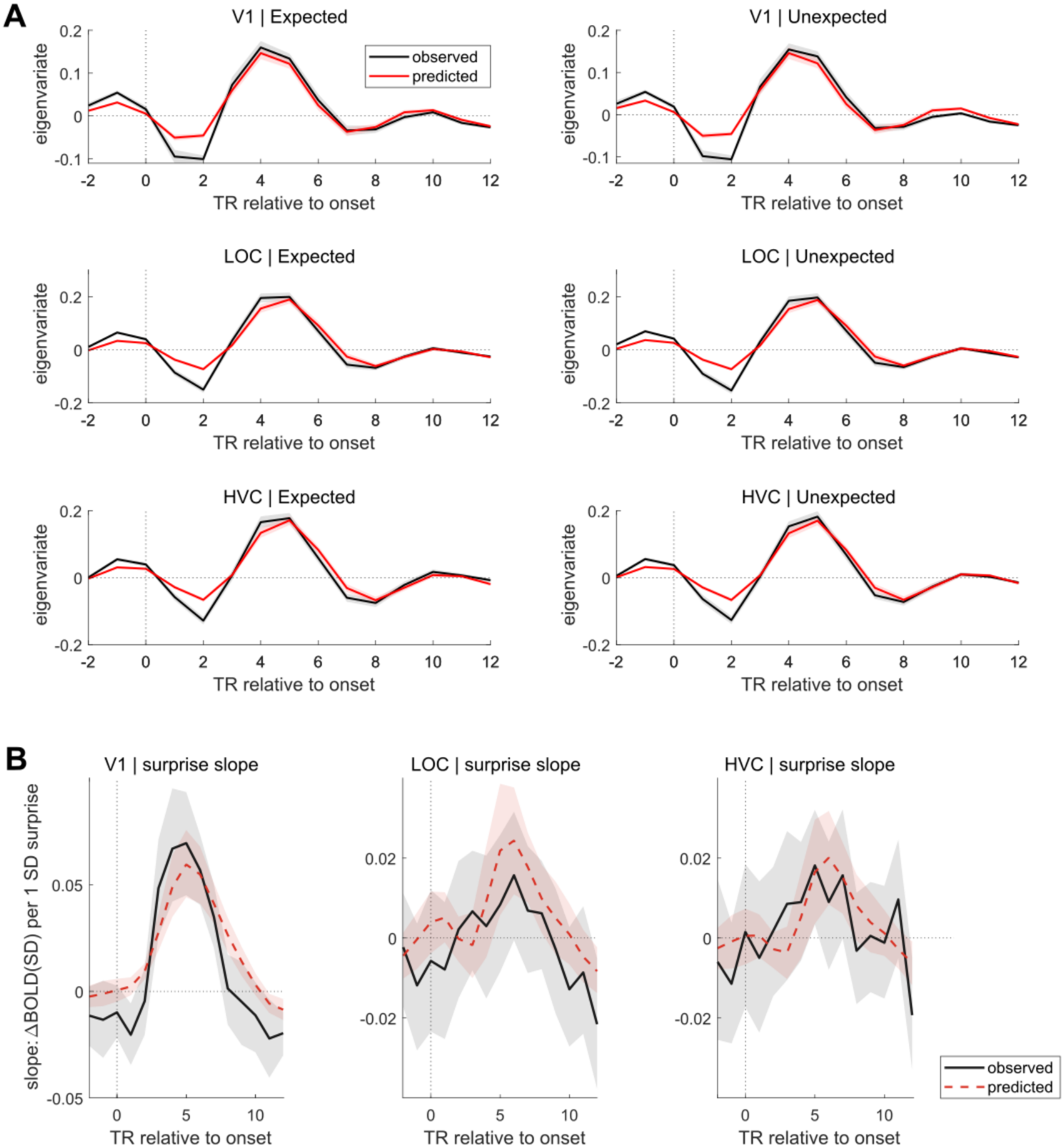
Peri-event responses and surprise slopes. Depicted are posterior predictive checks of whether the fitted DCMs reproduce the regional responses. **(A)** Group-mean (±SEM) observed and model-predicted peri-event responses per region and condition (expected and unexpected stimulus trials). **(B)** Surprise slopes, showing the surprise response in the observed and predicted signal. In brief, for each participant, ROI and peri-event time point, the observed and the predicted responses on unexpected trials were regressed on the trial-wise high-level surprise values. Therefore, the slopes indicate how much the response at each time point is scaled by surprise. These slopes were then averaged across participants, with 95% CIs derived from 2,000 bootstrap resamples of participants. Agreement between observed and predicted slopes indicates that the model captures how responses scale with surprise (see Materials and Methods).

**S7 Fig.**
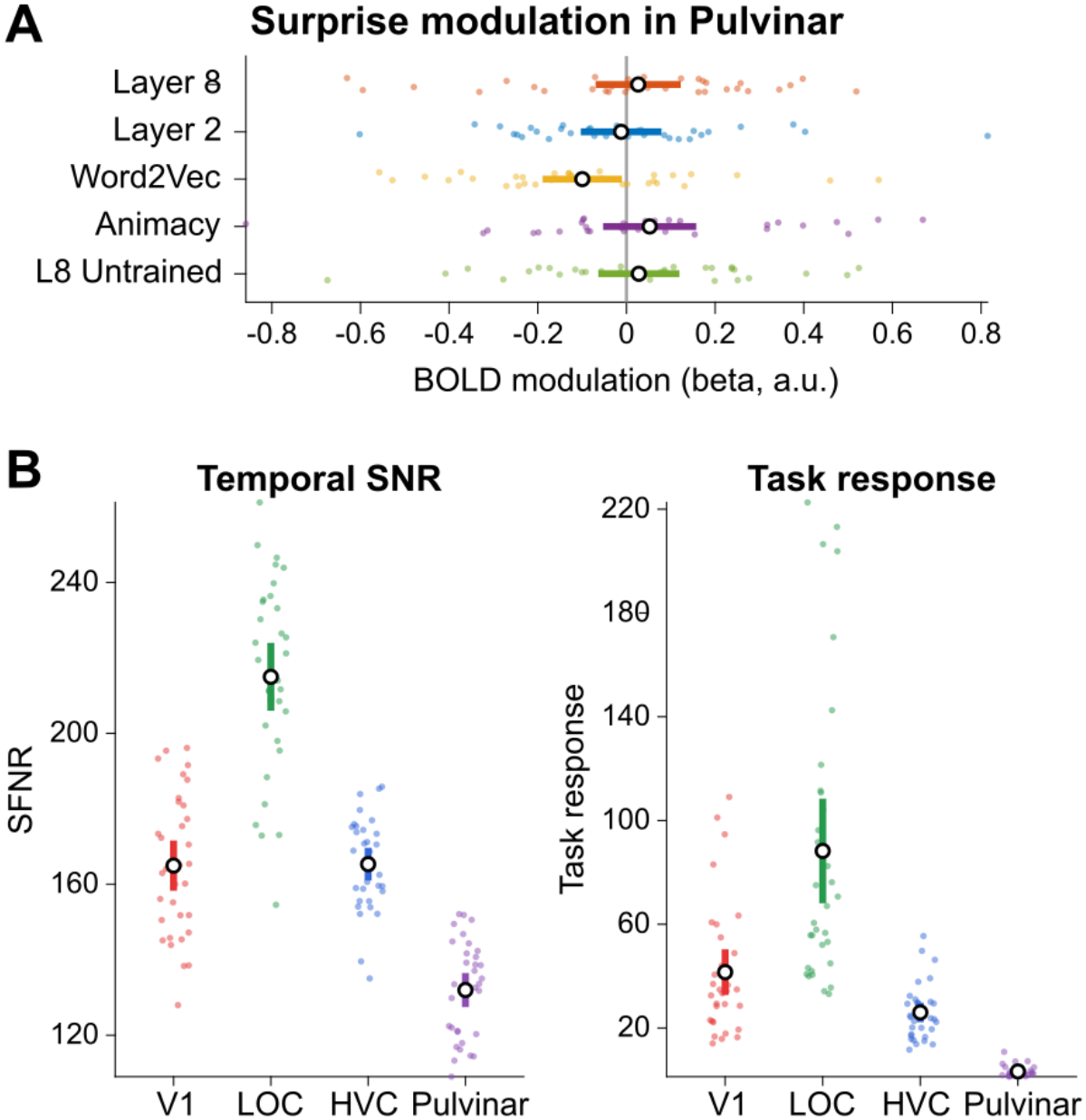
Why the pulvinar was not modeled. **(A)** Results of the five surprise metrics GLM analysis in pulvinar. In the present analysis pulvinar shows no significant sensitivity to visual surprise. **(B)** Comparison of signal to noise ratio and task responsiveness between the pulvinar ROI and the three cortical visual ROIs. Pulvinar has lower signal to noise ratios compared to visual ROIs, and critically shows little task responsiveness, making successful inclusion in any model unlikely. However, we note that this result does not rule out that pulvinar signals (visual) surprise but instead reflects a limitation of the available data and analysis.

**S1 Table.**
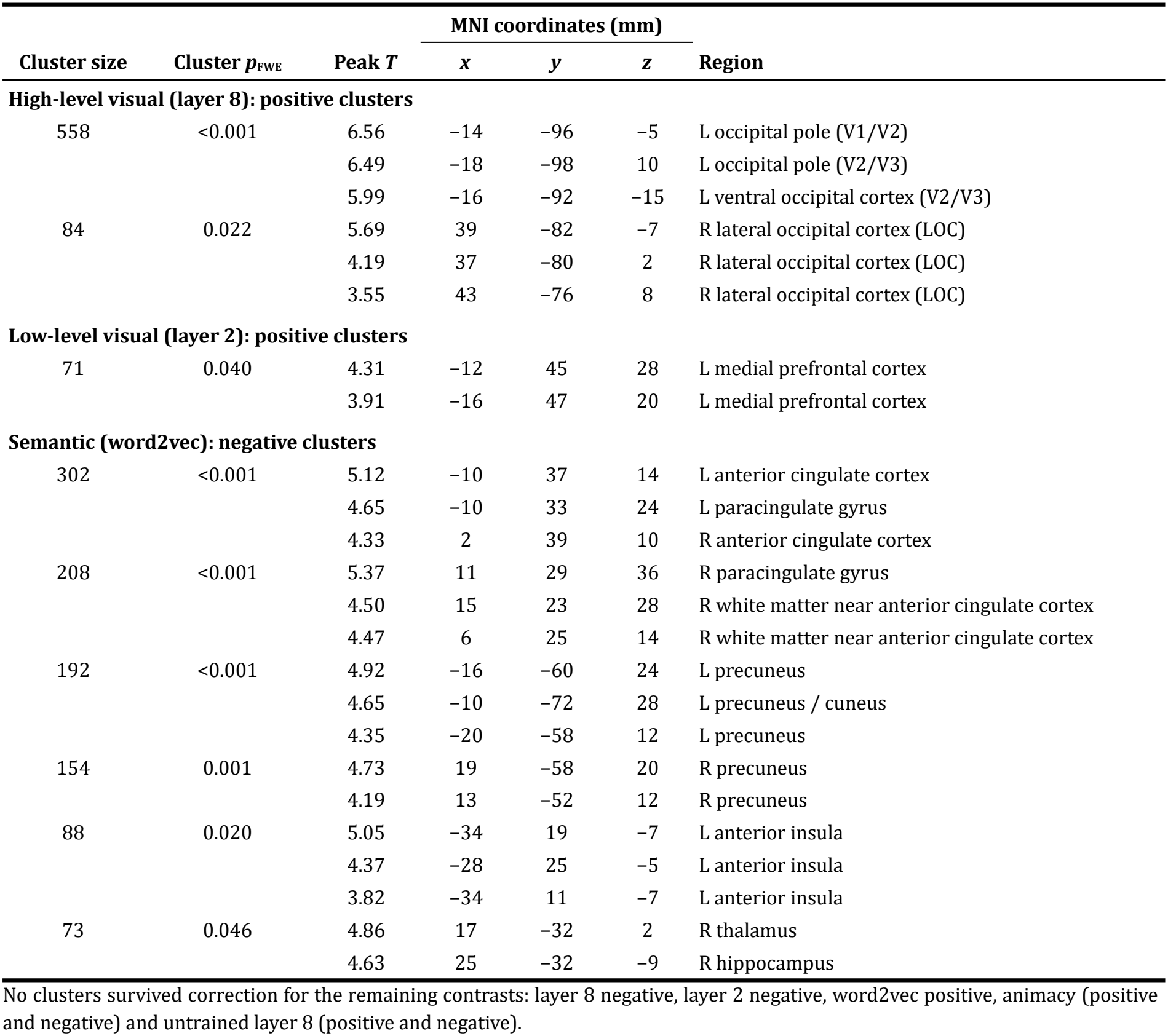
Clusters surviving correction in the whole-brain analysis. Group-level effects (*n* = 33) of the five surprise metrics, entered as parametric modulators in the voxel-wise GLM analysis. Positive and negative effects were tested as separate one-tailed contrasts at a cluster-forming threshold of *p* < 0.001 (uncorrected) and a family-wise error (FWE) correction at the cluster level of *p* < 0.05. Cluster size in number of voxels. Up to three local maxima are listed per cluster. MNI152NLin2009cAsym space. Region labels are based on the Harvard-Oxford and Julich-Brain atlases. L = left; R = right.

**S2 Table.** Volume of interest properties per participant and region. Hemisphere selected for each participant (Hem: L = left; R = right), center of the 6 mm VOI sphere in each region (MNI coordinates in mm), number of voxels, and percentage of variance explained by the first eigenvariate. Mean and SD of *x* are computed on absolute values.

|  |  | **V1** |  |  |  |  | **LOC** |  |  |  |  | **HVC** |  |  |  |  |
| **Participant** | **Hem** | ***x*** | ***y*** | ***z*** | **Voxels** | **Variance (%)** | ***x*** | ***y*** | ***z*** | **Voxels** | **Variance (%)** | ***x*** | ***y*** | ***z*** | **Voxels** | **Variance (%)** |
|---|---|---|---|---|---|---|---|---|---|---|---|---|---|---|---|---|
| sub-001 | R | 19 | –102 | –3 | 73 | 75.8 | 53 | –74 | 6 | 69 | 69.6 | 33 | –44 | –23 | 95 | 51.1 |
| sub-002 | L | –14 | –106 | –3 | 84 | 74.3 | –48 | –80 | –5 | 92 | 68.7 | –44 | –66 | –21 | 95 | 57.5 |
| sub-003 | L | –8 | –104 | –3 | 78 | 64.0 | –38 | –88 | 4 | 95 | 70.7 | –46 | –60 | –15 | 95 | 59.3 |
| sub-005 | L | –16 | –102 | 4 | 82 | 63.7 | –42 | –88 | 6 | 88 | 55.4 | –38 | –64 | –17 | 95 | 55.0 |
| sub-006 | R | 19 | –100 | –3 | 83 | 53.5 | 45 | –84 | –9 | 74 | 61.7 | 33 | –44 | –23 | 95 | 48.7 |
| sub-007 | L | –16 | –98 | –7 | 86 | 56.9 | –50 | –76 | –9 | 86 | 66.2 | –36 | –60 | –17 | 95 | 49.2 |
| sub-008 | L | –8 | –96 | –7 | 95 | 57.4 | –50 | –82 | –5 | 62 | 71.2 | –26 | –72 | –17 | 95 | 61.6 |
| sub-009 | L | –18 | –98 | –1 | 85 | 62.1 | –42 | –82 | 8 | 94 | 70.4 | –24 | –68 | –7 | 95 | 67.0 |
| sub-010 | R | 8 | –100 | 2 | 50 | 85.5 | 39 | –86 | –3 | 94 | 77.4 | 27 | –54 | –17 | 95 | 49.3 |
| sub-011 | L | –12 | –104 | 4 | 68 | 59.1 | –46 | –84 | –1 | 91 | 67.3 | –38 | –62 | –17 | 95 | 49.3 |
| sub-012 | R | 11 | –100 | 22 | 52 | 67.7 | 35 | –88 | –9 | 94 | 68.4 | 41 | –66 | –19 | 95 | 42.7 |
| sub-013 | L | –14 | –90 | –17 | 67 | 49.6 | –48 | –74 | –15 | 77 | 63.3 | –38 | –60 | –19 | 95 | 49.8 |
| sub-014 | L | –8 | –100 | –7 | 84 | 65.5 | –46 | –80 | –13 | 83 | 76.4 | –48 | –58 | –15 | 95 | 58.8 |
| sub-017 | L | –10 | –106 | –1 | 55 | 72.6 | –30 | –96 | 8 | 89 | 77.1 | –34 | –52 | –19 | 95 | 61.8 |
| sub-018 | R | 8 | –96 | –7 | 94 | 74.5 | 39 | –90 | –3 | 86 | 78.7 | 39 | –60 | –19 | 95 | 46.5 |
| sub-019 | L | –4 | –92 | –13 | 71 | 72.7 | –44 | –78 | –17 | 79 | 67.8 | –42 | –54 | –21 | 95 | 55.7 |
| sub-020 | L | –12 | –106 | 4 | 79 | 60.5 | –32 | –98 | –1 | 77 | 68.7 | –40 | –66 | –19 | 95 | 63.1 |
| sub-021 | L | –4 | –98 | 4 | 83 | 59.7 | –44 | –82 | –11 | 90 | 57.2 | –46 | –56 | –13 | 95 | 56.5 |
| sub-022 | R | 13 | –88 | 6 | 95 | 73.7 | 39 | –88 | 4 | 86 | 80.9 | 25 | –52 | –17 | 95 | 50.5 |
| sub-023 | R | 15 | –94 | –5 | 95 | 69.9 | 37 | –84 | 14 | 93 | 73.7 | 35 | –46 | –19 | 95 | 50.1 |
| sub-025 | L | –12 | –104 | –13 | 40 | 68.9 | –50 | –76 | –13 | 76 | 73.1 | –30 | –64 | –7 | 93 | 46.1 |
| sub-026 | L | –16 | –102 | –1 | 76 | 74.1 | –46 | –86 | 4 | 62 | 75.1 | –44 | –58 | –19 | 95 | 56.8 |
| sub-028 | R | 23 | –98 | 14 | 76 | 75.5 | 51 | –76 | –3 | 72 | 73.3 | 33 | –68 | –19 | 93 | 59.8 |
| sub-029 | L | –14 | –102 | –1 | 95 | 63.0 | –30 | –96 | 2 | 94 | 66.9 | –26 | –74 | –7 | 94 | 59.0 |
| sub-030 | L | –12 | –96 | –11 | 95 | 58.7 | –22 | –88 | –11 | 95 | 60.5 | –42 | –54 | –13 | 95 | 48.4 |
| sub-031 | L | –14 | –100 | –9 | 77 | 68.4 | –32 | –96 | 14 | 61 | 83.9 | –42 | –64 | –11 | 95 | 67.8 |
| sub-032 | L | –8 | –104 | –3 | 53 | 75.1 | –38 | –94 | –5 | 68 | 78.9 | –32 | –66 | –17 | 95 | 60.6 |
| sub-033 | L | –4 | –98 | –9 | 70 | 59.9 | –40 | –90 | 2 | 76 | 70.7 | –38 | –62 | –17 | 95 | 44.9 |
| sub-035 | L | –16 | –102 | –3 | 84 | 70.7 | –44 | –82 | –7 | 95 | 61.6 | –48 | –64 | –15 | 95 | 48.1 |
| sub-036 | L | –12 | –90 | –17 | 80 | 55.5 | –50 | –80 | –5 | 55 | 83.5 | –48 | –66 | –15 | 92 | 57.8 |
| sub-037 | L | –14 | –106 | –3 | 77 | 64.1 | –52 | –74 | –11 | 72 | 65.1 | –38 | –62 | –19 | 95 | 55.6 |
| sub-039 | R | 8 | –94 | 34 | 44 | 77.3 | 49 | –78 | –1 | 78 | 65.6 | 27 | –68 | –7 | 95 | 53.6 |
| sub-040 | L | –16 | –104 | 4 | 74 | 58.4 | –38 | –88 | 6 | 94 | 71.1 | –32 | –58 | –17 | 95 | 53.7 |
| Mean |  | 12 | –100 | –1 | 75.8 | 66.3 | 42 | –84 | –2 | 81.7 | 70.3 | 37 | –60 | –16 | 94.8 | 54.4 |
| SD |  | 5 | 5 | 10 | 15.2 | 8.2 | 8 | 7 | 8 | 11.8 | 7.1 | 7 | 7 | 4 | 0.7 | 6.4 |

**S3 Table.** Bayesian model average of the average-connectivity **(A) parameters**. Posterior expectation, 90% credible interval and posterior probability (Pp) that the parameter is non-zero for all nine parameters. Extrinsic connections are in Hz. Self-connections are log scaling parameters, where the effective self-connection is −0.5·exp(estimate) Hz, with its interval obtained by transforming the endpoints.

| **Connection** | **Estimate** | **90% credible interval** | **Effective self-connection (Hz)** | **Pp** |
|---|---|---|---|---|
| *Self-connections (log scaling parameters)* |  |  |  |  |
| V1 self | −0.91 | [−0.98, −0.83] | −0.20 [−0.22, −0.19] | 1.000 |
| LOC self | 0.80 | [0.75, 0.86] | −1.12 [−1.18, −1.05] | 1.000 |
| HVC self | 0.64 | [0.59, 0.69] | −0.95 [−1.00, −0.90] | 1.000 |
| *Forward connections (Hz)* |  |  |  |  |
| V1→LOC | 1.30 | [1.23, 1.36] | – | 1.000 |
| V1→HVC | 1.33 | [1.26, 1.40] | – | 1.000 |
| LOC→HVC | −0.46 | [−0.52, −0.39] | – | 1.000 |
| *Backward connections (Hz)* |  |  |  |  |
| LOC→V1 | −0.41 | [−0.56, −0.26] | – | 1.000 |
| HVC→V1 | −0.12 | [−0.30, 0.05] | – | 0.768 |
| HVC→LOC | −0.28 | [−0.34, −0.22] | – | 1.000 |

**S4 Table.** Bayesian model average of the surprise-modulation **(B) parameters.** Posterior expectation, 90% credible interval and posterior probability (Pp) that the parameter is non-zero for all nine parameters. Extrinsic connections are in Hz. Estimates are changes per standard deviation (SD) of surprise. The Bayes factor is Pp/(1 − Pp).

| **Connection** | **Estimate** | **90% credible interval** | **Pp** | **Bayes factor** |
|---|---|---|---|---|
| *Self-connections (log scaling per SD of surprise)* |  |  |  |  |
| V1 self | −0.24 | [−0.36, −0.12] | 0.990 | 100 |
| LOC self | 0.35 | [0.13, 0.57] | 0.946 | 18 |
| HVC self | 0.00 | – | 0.000 | – |
| *Forward connections (Hz per SD of surprise)* |  |  |  |  |
| V1→LOC | −0.11 | [−0.18, −0.03] | 0.925 | 12 |
| V1→HVC | −0.07 | [−0.15, 0.01] | 0.724 | 2.6 |
| LOC→HVC | 0.00 | – | 0.000 | – |
| *Backward connections (Hz per SD of surprise)* |  |  |  |  |
| LOC→V1 | 0.00 | – | 0.000 | – |
| HVC→V1 | 0.00 | – | 0.000 | – |
| HVC→LOC | 0.30 | [0.15, 0.45] | 0.976 | 41 |

**S5 Table.** Net coupling as a function of surprise. Net coupling for the five connections with a non-zero surprise modulation at the average unexpected event and at one and two standard deviations (SD) of surprise. Net coupling is the total strength of a connection at a given level of surprise; i.e., the average strength (A matrix) plus the surprise dependent change (B matrix), scaled by the level of surprise (u in SD units, where u = 0 corresponds to the average connectivity). Extrinsic connections are computed as A + u·B and self-connections as −0.5·exp(A + u·B), with u the surprise level in SD.

|  | **Net coupling in Hz [90% credible interval]** |  |  |
| **Connection** | **Average unexpected event (0 SD)** | **+1 SD of surprise** | **+2 SD of surprise** |
|---|---|---|---|
| V1 self | −0.20 [−0.22, −0.19] | −0.16 [−0.18, −0.14] | −0.12 [−0.16, −0.10] |
| LOC self | −1.12 [−1.18, −1.05] | −1.59 [−2.00, −1.27] | −2.27 [−3.53, −1.46] |
| HVC→LOC<sup>a</sup> | −0.28 [−0.34, −0.22] | 0.02 [−0.15, 0.18] | 0.31 [0.01, 0.62] |
| V1→LOC | 1.30 [1.23, 1.36] | 1.19 [1.09, 1.29] | 1.08 [0.92, 1.24] |
| V1→HVC | 1.33 [1.26, 1.40] | 1.26 [1.15, 1.37] | 1.19 [1.00, 1.37] |

<sup>a</sup> The point estimate crosses zero at 0.95 SD of surprise (90% credible interval [0.44, 1.46]).

**S6 Table.** Model and family posteriors for the 21 pre-specified architectures. Models are ordered by posterior probability. Dots mark the connections that surprise could modulate. Log evidence is expressed relative to the full model (model 6). FB = feedback; FF = feedforward; Bidir. = bidirectional; partial = modulation only between LOC and HVC; full = along the hierarchy from V1 via LOC to HVC; + skip = additionally the connection(s) between HVC and V1; None = no modulated connection between regions.

|  |  | **Self-connections** |  |  | **Forward** |  |  | **Backward** |  |  |  |  |  |
| **#** | **Extrinsic configuration** | **V1** | **LOC** | **HVC** | **V1→LOC** | **V1→HVC** | **LOC→HVC** | **LOC→V1** | **HVC→V1** | **HVC→LOC** | **Log evidence** | **Posterior probability** | **V1 family** |
|---|---|---|---|---|---|---|---|---|---|---|---|---|---|
| 1 | FB, partial | ● | ● | ● |  |  |  |  |  | ● | 2.38 | 0.312 | Gain only |
| 2 | FB, partial | ● |  |  |  |  |  |  |  | ● | 1.96 | 0.205 | Gain only |
| 3 | Bidir., partial | ● | ● | ● |  |  | ● |  |  | ● | 1.75 | 0.166 | Gain only |
| 4 | Bidir., full | ● | ● | ● | ● |  | ● | ● |  | ● | 1.37 | 0.114 | Feedback |
| 5 | Bidir., partial | ● |  |  |  |  | ● |  |  | ● | 1.11 | 0.088 | Gain only |
| 6 | Bidir., full + skip | ● | ● | ● | ● | ● | ● | ● | ● | ● | 0.00 | 0.029 | Feedback |
| 7 | FF, partial | ● |  |  |  |  | ● |  |  |  | −0.10 | 0.026 | Gain only |
| 8 | FB, full | ● | ● | ● |  |  |  | ● |  | ● | −0.15 | 0.025 | Feedback |
| 9 | FF, full | ● | ● | ● | ● |  | ● |  |  |  | −0.42 | 0.019 | Gain only |
| 10 | FF, partial | ● | ● | ● |  |  | ● |  |  |  | −2.04 | 0.004 | Gain only |
| 11 | FB, full + skip | ● | ● | ● |  |  |  | ● | ● | ● | −2.05 | 0.004 | Feedback |
| 12 | None | ● | ● | ● |  |  |  |  |  |  | −2.31 | 0.003 | Gain only |
| 13 | FB, partial |  |  |  |  |  |  |  |  | ● | −2.75 | 0.002 | Unmodulated |
| 14 | FF, full |  |  |  | ● |  | ● |  |  |  | −3.21 | 0.001 | Unmodulated |
| 15 | None |  |  |  |  |  |  |  |  |  | −3.39 | 0.001 | Unmodulated |
| 16 | Bidir., partial |  |  |  |  |  | ● |  |  | ● | −3.53 | 0.001 | Unmodulated |
| 17 | Bidir., full |  |  |  | ● |  | ● | ● |  | ● | −4.32 | <0.001 | Feedback |
| 18 | FF, partial |  |  |  |  |  | ● |  |  |  | −4.80 | <0.001 | Unmodulated |
| 19 | FB, full |  |  |  |  |  |  | ● |  | ● | −5.15 | <0.001 | Feedback |
| 20 | Bidir., full + skip |  |  |  | ● | ● | ● | ● | ● | ● | −5.67 | <0.001 | Feedback |
| 21 | FB, full + skip |  |  |  |  |  |  | ● | ● | ● | −7.20 | <0.001 | Feedback |

**Family posterior probabilities:**
Feedback to V1 (modulated feedback into V1, with or without modulated self-connections) = 0.172;
V1 gain only (modulated V1 self-connection without modulated feedback into V1) = 0.820;
V1 unmodulated (neither the V1 self-connection nor feedback into V1 modulated) = 0.008.

**S7 Table.** Participant-level DCM diagnostics. Listed are for each participant: the explained variance in percent, the largest absolute extrinsic connection of the A matrix in Hz, the correlation between observed and model-predicted regional time series, and the hemodynamic estimates in physical units (transit time per VOI; signal decay κ; and ε, the ratio of intra- to extravascular signal).

| **Participant** | **Explained variance (%)** | **Largest connection (Hz)** | **Observed vs predicted *r*** |  |  | **Transit time (s)** |  |  | **Decay κ (Hz)** | **ε** |
|  |  |  | **V1** | **LOC** | **HVC** | **V1** | **LOC** | **HVC** |  |  |
|---|---|---|---|---|---|---|---|---|---|---|
| sub-001 | 10.3 | 1.59 | 0.36 | 0.34 | 0.27 | 1.97 | 1.48 | 1.10 | 0.49 | 0.96 |
| sub-002 | 23.5 | 1.45 | 0.46 | 0.51 | 0.51 | 2.48 | 1.08 | 1.46 | 0.40 | 0.64 |
| sub-003 | 18.5 | 2.01 | 0.45 | 0.51 | 0.37 | 1.72 | 0.78 | 1.16 | 0.57 | 1.20 |
| sub-005 | 12.9 | 1.54 | 0.41 | 0.40 | 0.27 | 1.57 | 1.37 | 1.19 | 0.48 | 1.57 |
| sub-006 | 9.5 | 1.38 | 0.22 | 0.36 | 0.32 | 2.60 | 1.32 | 1.20 | 0.60 | 1.01 |
| sub-007 | 8.7 | 1.14 | 0.27 | 0.34 | 0.27 | 1.97 | 1.45 | 1.70 | 0.66 | 1.07 |
| sub-008 | 19.0 | 1.49 | 0.41 | 0.51 | 0.40 | 1.70 | 1.01 | 1.48 | 0.53 | 1.24 |
| sub-009 | 24.3 | 1.39 | 0.44 | 0.53 | 0.51 | 2.26 | 1.07 | 1.25 | 0.55 | 0.91 |
| sub-010 | 9.7 | 1.77 | 0.33 | 0.43 | 0.27 | 1.56 | 1.09 | 1.27 | 0.52 | 1.35 |
| sub-011 | 25.2 | 1.67 | 0.49 | 0.57 | 0.45 | 2.01 | 0.87 | 1.36 | 0.46 | 0.86 |
| sub-012 | 16.4 | 1.52 | 0.36 | 0.44 | 0.39 | 2.38 | 1.00 | 1.41 | 0.54 | 0.82 |
| sub-013 | 14.2 | 1.47 | 0.29 | 0.47 | 0.36 | 2.40 | 1.22 | 1.07 | 0.64 | 0.98 |
| sub-014 | 15.1 | 1.43 | 0.33 | 0.47 | 0.27 | 2.01 | 1.05 | 1.71 | 0.73 | 1.04 |
| sub-017 | 14.2 | 1.73 | 0.39 | 0.42 | 0.37 | 2.05 | 0.82 | 1.44 | 0.51 | 1.14 |
| sub-018 | 20.2 | 1.63 | 0.41 | 0.53 | 0.37 | 2.07 | 0.99 | 1.56 | 0.50 | 0.79 |
| sub-019 | 8.3 | 1.53 | 0.23 | 0.34 | 0.39 | 1.93 | 1.19 | 1.30 | 0.58 | 1.18 |
| sub-020 | 13.0 | 1.28 | 0.28 | 0.45 | 0.34 | 2.56 | 1.27 | 1.13 | 0.50 | 1.05 |
| sub-021 | 16.9 | 1.88 | 0.39 | 0.50 | 0.40 | 1.63 | 0.97 | 0.99 | 0.80 | 1.47 |
| sub-022 | 9.8 | 1.74 | 0.30 | 0.37 | 0.27 | 2.28 | 1.41 | 1.07 | 0.59 | 0.84 |
| sub-023 | 7.0 | 1.08 | 0.24 | 0.29 | 0.27 | 2.44 | 1.32 | 1.65 | 0.55 | 0.98 |
| sub-025 | 13.0 | 1.25 | 0.32 | 0.43 | 0.25 | 1.91 | 1.21 | 1.51 | 0.51 | 1.17 |
| sub-026 | 18.4 | 1.65 | 0.41 | 0.47 | 0.42 | 1.78 | 0.97 | 1.49 | 0.47 | 1.04 |
| sub-028 | 21.0 | 1.96 | 0.48 | 0.51 | 0.38 | 1.44 | 1.13 | 0.98 | 0.52 | 1.53 |
| sub-029 | 15.9 | 0.95 | 0.44 | 0.44 | 0.32 | 2.35 | 1.42 | 1.68 | 0.65 | 0.80 |
| sub-030 | 9.0 | 0.80 | 0.31 | 0.34 | 0.26 | 2.60 | 1.20 | 1.47 | 0.49 | 0.92 |
| sub-031 | 30.6 | 1.81 | 0.51 | 0.64 | 0.54 | 1.55 | 0.92 | 1.01 | 0.56 | 1.16 |
| sub-032<sup>†</sup> | 21.6 | 1.05 | 0.59 | 0.29 | 0.50 | 1.11 | *5.46* | 1.06 | 0.48 | *0.38* |
| sub-033 | 13.3 | 1.66 | 0.28 | 0.44 | 0.36 | 2.08 | 0.92 | 1.38 | 0.51 | 1.13 |
| sub-035 | 13.4 | 1.31 | 0.29 | 0.51 | 0.34 | 2.44 | 0.92 | 0.98 | 0.43 | 0.99 |
| sub-036 | 14.6 | 1.05 | 0.29 | 0.43 | 0.42 | 2.45 | 1.27 | 1.35 | 0.64 | 0.98 |
| sub-037 | 17.3 | 1.62 | 0.43 | 0.48 | 0.33 | 1.65 | 1.07 | 1.42 | 0.50 | 0.97 |
| sub-039 | 12.8 | 1.80 | 0.32 | 0.49 | 0.40 | 2.17 | 1.10 | 0.80 | 0.61 | 0.88 |
| sub-040 | 34.4 | 1.33 | 0.54 | 0.64 | 0.55 | 2.23 | 0.97 | 1.40 | 0.29 | 1.03 |
| Mean | 16.1 | 1.48 | 0.37 | 0.45 | 0.37 | 2.04 | 1.25 | 1.30 | 0.54 | 1.03 |
| SD | 6.4 | 0.30 | 0.09 | 0.09 | 0.09 | 0.38 | 0.78 | 0.24 | 0.10 | 0.24 |
| Minimum | 7.0 | 0.80 | 0.22 | 0.29 | 0.25 | 1.11 | 0.78 | 0.80 | 0.29 | 0.38 |
| Maximum | 34.4 | 2.01 | 0.59 | 0.64 | 0.55 | 2.60 | 5.46 | 1.71 | 0.80 | 1.57 |

<sup>†</sup> Participant excluded in the outlier control analysis; deviation of more than 3 SD from the group mean on at least one hemodynamic parameter (transit time per VOI, decay κ, ε).

**S1 Text. Participant-level diagnostics**.

In all 33 participants at least one extrinsic connection clearly exceeded the conventional 1/8 Hz criterion (mean = 1.48 Hz, minimum = 0.80 Hz). The data informed the models in every participant: at least five of the nine average-connectivity parameters had a 90% CI excluding zero (median = 7). Regional eigenvariates were good one-dimensional summaries of their volumes (mean first-component variance: 66% [50%, 86%] in V1, 70% [55%, 84%] in LOC and 54% [43%, 68%] in HVC; S2 Table) and were, as expected, coupled but distinct (mean pairwise *r* ≈ 0.45 to 0.59). The observed and predicted time series for six example participants are shown in S5 Fig. Group-mean peri-event responses predicted by the model closely tracked the observed responses in every region and condition (S6A Fig), and, as expected, reproduced that responses scaled with trial-wise surprise (surprise slopes; S6B Fig). In sum, the diagnostics indicate that the data informed the model in every participant and supported the group-level inference.

